# BurstKin: a local burst-model representation for RNA velocity

**DOI:** 10.64898/2026.12.05.771564

**Authors:** Qigang Li, Yuan-Ming Zhang

**Author notes:** Correspondence: ∗Yuan-Ming Zhang, College of Plant Science and Technology, Huazhong Agricultural University, Wuhan 430070, China.

## Abstract

Transcriptional bursting is a fundamental property of gene expression, yet most RNA velocity models either ignore the bursty generative process or fit its parameters to pooled cells or topics rather than locally. To address this, we present BurstKin, a local burst-model representation that encodes each cell by an effective burst frequency and size learned from its neighbourhood. The fitted mean, scaled by library size and unspliced fraction, gives the expected new-RNA level, and the residual of smoothed unspliced expression from this expectation is a velocity field. In 4sU-labeled NASC-seq2 fibroblasts, we show that conventional cell-pooled burst fits underestimate burst frequency of cell-type-specific genes, whereas BurstKin preserves local structure across four representation datasets with low spurious gene–gene correlations. On five velocity benchmarks, its field ranks first on pooled AUC and CBDir. In two more complex datasets—the gastrulation atlas and the Arabidopsis root—BurstKin recovers 22 of 29 known lineage edges and 17 of 18 MEM directions on the BurstKin DPT axis. When summarized descriptively, BurstKin has the lowest mean rank among eight methods across the 12 evaluation metrics (2.6/8). BurstKin shows that a local generative burst-model representation provides a competitive velocity field across scales.

## Introduction

Transcription occurs in bursts: promoters switch between active and inactive states, so the number of mRNA molecules in a cell is a draw from a distribution shaped by promoter kinetics rather than a fixed concentration (Raj & van Oudenaarden, 2008; Peccoud & Ycart, 1995; Raj et al., 2006; Rodriguez & Larson, 2020). The Beta–Poisson model makes this picture quantitative with an on-rate, an off-rate and a synthesis rate, whose mean and variance can be compared with single-cell counts (Friedman et al., 2006; Cai et al., 2006; Kim & Marioni, 2013; Vu et al., 2016). Burst frequency and burst size have been measured across genes, cell types and perturbations (Suter et al., 2011; Dar et al., 2012; Ochiai et al., 2020; Nicolás et al., 2018; Fukaya et al., 2016) and provide effective coordinates for cell state; burst frequency carries much of the difference between cell types (Larsson et al., 2019). A pooled fit, however, averages over cell states: for a gene expressed in only a subset of cells, the pooled parameters describe a mixture rather than the expressing subpopulation.

To use this state dependence for velocity, a model needs a per-cell expectation for new RNA. RNA velocity methods estimate a direction of change from spliced and unspliced counts or from labeled new and old RNA (La Manno et al., 2018; Bergen et al., 2020; Gao et al., 2022; Aivazidis et al., 2025), but most do not model the bursting that generates these counts, and imputation can create gene–gene correlations that were not present in the data (Ly & Vingron, 2022). Burst-based methods fit a mechanistic model, but they usually pool cells to obtain one set of parameters per gene, or fit a topic-level or latent-variable version of the model (Vu et al., 2016; Luo et al., 2022; Huang et al., 2026; Zhou et al., 2026; Carilli et al., 2024; Gao et al., 2024). Fitting several parameters to a single cell–gene count is not identifiable in general (Grima & Esmenjaud, 2024; Gu et al., 2025). Methods that reconstruct expression do not model the process that generates it (van Dijk et al., 2018; Huang et al., 2018; Eraslan et al., 2019; Linderman et al., 2022), and graph methods summarize a cell–cell graph into cluster-level connections (Wolf et al., 2019; Weiler et al., 2024); neither supplies a per-cell burst baseline. What is missing is a per-cell, low-dimensional description of the burst process.

A single cell’s neighbourhood supports such a description. We fit a local burst-model representation, BurstKin. A small network uses features of each cell’s expression neighbourhood to predict an effective burst frequency and size; the fitted model is a two-parameter negative-binomial model (NB2D) that outputs these two values, whose product is the normalised mean. Under the same features and training budget, NB2D matches a Beta–Poisson variant (BP3R) and outperforms Poisson and Gaussian objectives in variance calibration, while all objectives fit the mean similarly. The fitted mean is a reconstruction readout, and the fitted variance sets the scale for the new-RNA residual used below.

Here we show that the same fit yields a velocity field. Multiplying the fitted mean by the relative library size and the gene’s unspliced fraction gives the expected new RNA; the residual of smoothed unspliced expression from this expectation defines the field. Because velocity performance depends on dataset, metric and graph, we benchmark the field on five standard datasets against external methods, and coarse-grain it into cluster-level directions in mouse gastrulation and Arabidopsis root, where truth sets can be defined without velocity. CellRank is used only as a downstream consistency check.

## Results

### Pooling underestimates burst frequency of cell-type-specific genes

We first analysed a dataset in which cell state and burst parameters can be compared directly. NASC-seq2 labels new RNA with 4sU and profiles mouse tail fibroblasts (Hendriks et al., 2024). After filtering, 8,789 cells remain. On the exact 30-nearest-neighbour graph, Leiden clustering at resolution 0.55 identifies eight clusters (Fig. 1a). C0–C5 exhibit distinct marker programmes: C0 is a progenitor-like fibroblast state (*Cd248*, *Postn*), C1 is myofibroblast-like (*Acta2*, *Tagln*, *Cnn1*), C2 is tendon-like (*Scx*, *Mkx*, *Prg4*), C3 is a secretory fibroblast state (*Efemp2*, *Sned1*, *Bgn*), and C4 and C5 are cycling states (*Pclaf*, *Cdk1*; *Mki67*, *Birc5*) (Fig. 1b). C6 is a small pericyte/mural group and C7 is low quality; both are excluded from the marker and refit panels.

**Figure 1.**
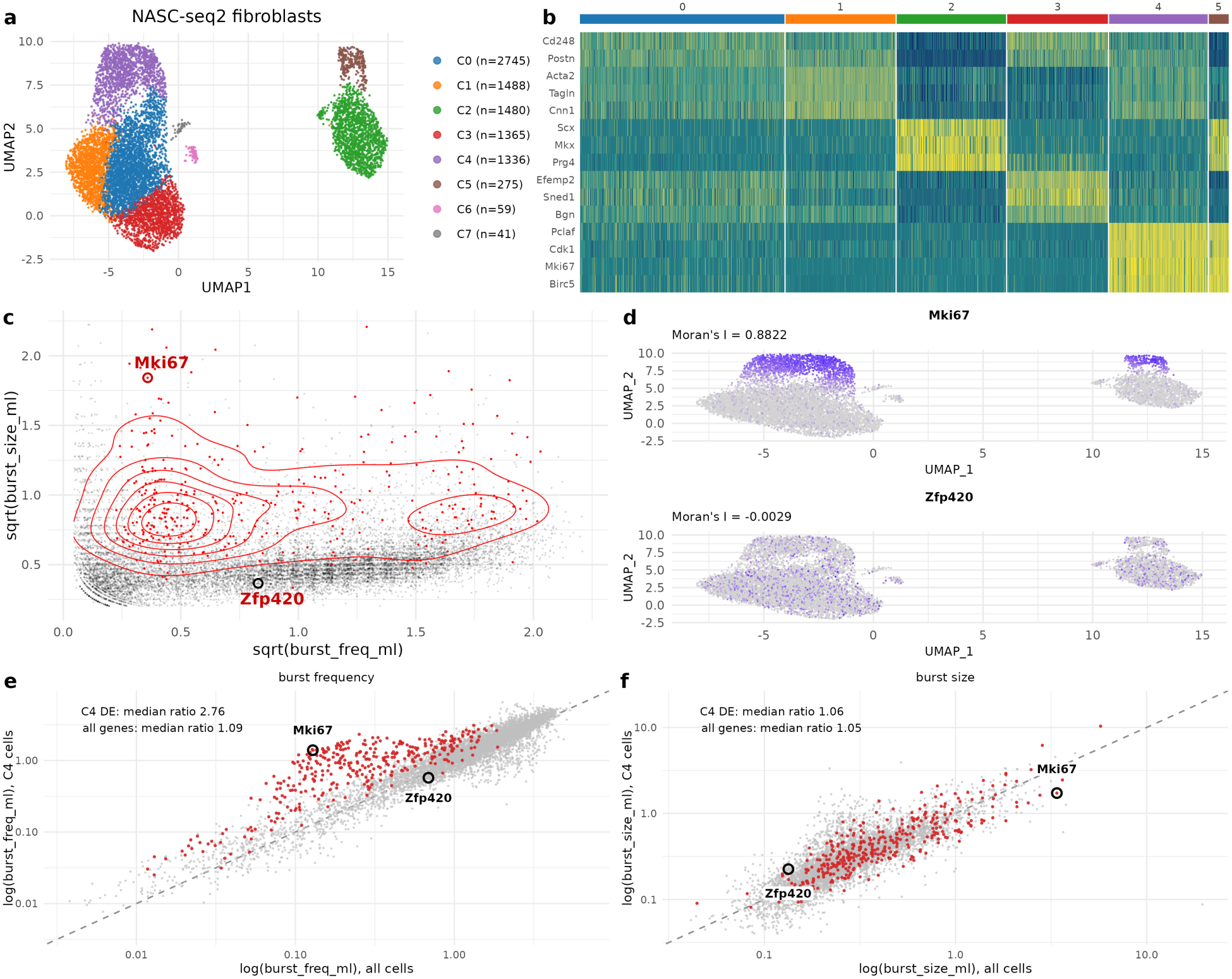
Pooling underestimates burst frequency of cell-type-specific genes. (**a**) UMAP of 8,789 NASC-seq2 cells coloured by the eight clusters. (**b**) Marker-gene heatmap for C0–C5; C6 (pericyte/mural) and C7 (low quality) are excluded. (**c**) Pooled burst frequency versus burst size across 12,918 genes (Spearman rho = 0.2502). Red points and contour mark genes with Moran’s I > 0.4 (n = 391); these genes deviate from the bulk burst size–frequency relation and have a higher BS/BF ratio. (**d**) Expression UMAPs of *Mki67* (Moran’s I = 0.8822) and *Zfp420* (Moran’s I = −0.0029). **(e)** C4 maximum-likelihood refit versus pooled burst frequency. Red points are the 367 C4 DE genes with estimable ML parameters; their median ratio is 2.76 (98.4% above the diagonal). Across all 7,675 genes the median ratio is 1.09. *Mki67* and *Zfp420* are highlighted as examples of a C4-restricted and a non-restricted gene. (**f**) The same comparison for burst size; the median ratio is 1.06 in C4 DE genes and 1.05 across all genes. C4 is a cycling cluster; the refit tests whether pooling recovers a distinct subpopulation programme, not whether the programme is cell-cycle-independent.

The population is transcriptionally heterogeneous. Moran’s I on the same graph identifies genes whose expression is spatially structured. Across 12,918 genes, pooled burst frequency and burst size are positively correlated (Spearman rho = 0.2502; Fig. 1c). The 391 genes with Moran’s I > 0.4, which mark cell-type-restricted expression, deviate from this bulk burst size–frequency relation and have a higher BS/BF ratio (Fig. 1c). The contrast is visible at the level of single genes. *Mki67* is confined to the cycling clusters (Moran’s I = 0.8822), whereas *Zfp420* shows no spatial structure (Moran’s I = −0.0029) (Fig. 1d). These two genes illustrate the two cases quantified in Fig. 1e–f: a C4-restricted gene and a gene expressed across clusters. A pooled fit that treats all cells as one population therefore averages over the structure that defines the dataset.

To test this consequence directly, we re-ran the authors’ maximum-likelihood burst inference on the cycling C4 subpopulation and compared it with the pooled fit on the same genes. In the 367 C4 DE genes with estimable ML parameters, the C4 fit gives a median burst-frequency ratio of 2.76 over pooled (98.4% of genes above the diagonal; Fig. 1e, red points). Across all 7,675 genes the median ratio is 1.09, as expected because most genes are not C4-specific. Burst size shows a much smaller shift (median ratio 1.06 in C4 DE genes; Fig. 1f). The C4-specific change is therefore predominantly in burst frequency; burst size does not show a C4-specific shift. C4 is a cycling cluster, so the test asks whether pooling recovers a distinct subpopulation programme, not whether that programme is cell-cycle-independent. A pooled parameter is a population average; for a gene expressed in a subset of cells, that average does not describe the expressing subpopulation.

### A local representation preserves structure without inventing it

A local representation avoids this averaging. BurstKin uses a two-parameter negative-binomial model, NB2D, for this purpose. For each cell–gene pair, a small network uses 31 features of the gene’s expression distribution in the cell’s neighbourhood—level and spread, quantiles, distance-weighted versions of the same statistics, library size, gene prevalence, and five shape statistics (zero fraction, Fano factor, squared coefficient of variation, skewness and kurtosis). It outputs log r and log b, where *r* is the effective burst frequency and *b* the effective burst size. The observation model is the negative-binomial steady state of a bursty birth–death process: the normalised mean is *r* · *b*, the normalised variance is *r* · *b* · (1 + *b*), the count-scale mean is *mu* = *r* · *b* · *L* / *T*, and the count-scale variance is *mu* + *mu*² / *r* (Methods; Supplementary Methods S3). The fit is amortised across cells and genes, so the same network can be applied to every cell–gene pair without fitting a separate model for each pair (Fig. 2a; Supplementary Methods S3).

**Figure 2.**
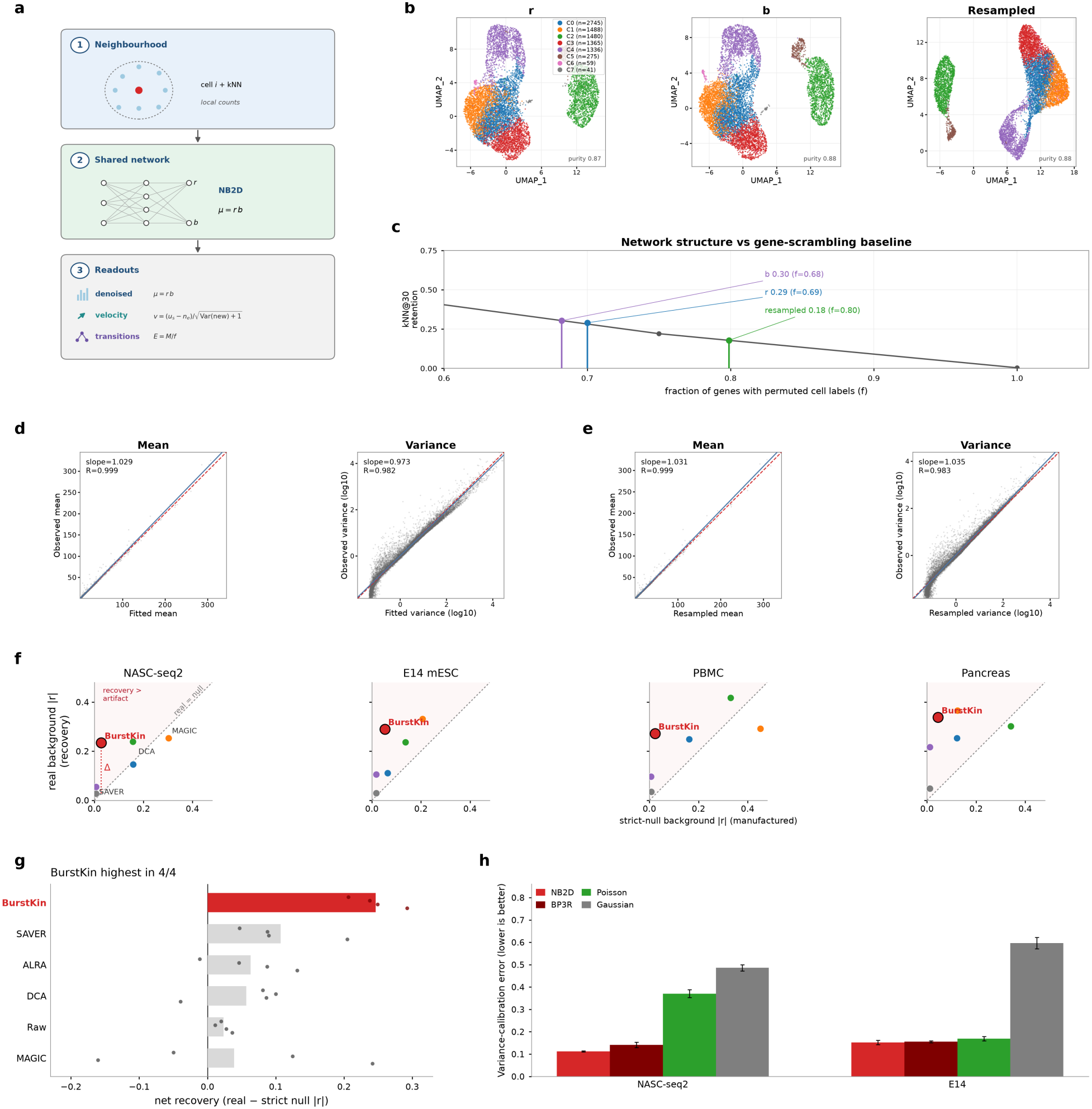
A local burst-model representation retains partial structure without manufacturing correlation. (**a**) Schematic of the 200-neighbour feature graph, the shared amortised NB2D network and the residual velocity field. (**b**) Method-specific UMAPs of the *r*, *b* and resampled feature spaces, coloured by the NASC-seq2 clusters in (a); kNN purity is 0.8691, 0.8765 and 0.8780 (*k* = 15). (**c**) kNN@30 retention against the gene-shuffling baseline; *r* 0.2897, *b* 0.3034, resampled 0.1778; baseline values at f = 0.25/0.50/0.75/1.00 are 0.7302/0.5270/0.2202/0.0034. (**d**) Fitted versus observed per-gene mean and variance (mean slope 1.0292, R = 0.9986; log-variance slope 0.9729, R = 0.9817). (**e**) Resampled versus observed moments (mean slope 1.0306, R = 0.9985; variance slope 1.0346, R = 0.9832). (**f**) Real versus strict-null background |r| in four datasets; the BurstKin gap is 0.2063 (NASC-seq2), 0.2376 (E14), 0.2491 (PBMC) and 0.2924 (pancreas). (**g**) Net recovery (real − strict null) across six methods; mean gap 0.2464 for BurstKin, 0.1073 for SAVER, 0.0634 for ALRA, 0.0570 for DCA, 0.0238 for raw and 0.0391 for MAGIC. (**h**) Held-out variance-calibration error (median | ln(pred_var/obs_var)|, lower is better) for NB2D, BP3R, Poisson and Gaussian on NASC-seq2 and E14 mESC (mean ± SD over three seeds).

Like NASC-seq2 (Fig. 1a), E14 mESC is transcriptionally heterogeneous. Its 1,526 cells separate into five clusters with distinct marker profiles (C0–C4; 223–367 cells each), including a primed/differentiated cluster marked by *Car2*, *Epcam*, *Pou3f1* and *Dnmt3b* and a stress-associated cluster marked by *Hspb1*, *Hspd1* and *Hspe1* (Supplementary Fig. S1). The representation is fitted to this mixed population, as it is for NASC-seq2.

We first assessed whether the representation preserves neighbourhood structure. The *r*, *b* and resampled feature spaces each recover the eight cluster labels with kNN purity 0.8691, 0.8765 and 0.8780 (*k* = 15; Fig. 2b). The kNN@30 retention is close to the gene-shuffling baseline at matched effective fraction: *r* 0.2897, *b* 0.3034 and resampled 0.1778, compared with baseline values of 0.7302 at f = 0.25, 0.5270 at f = 0.50, 0.2202 at f = 0.75 and 0.0034 at f = 1.00 (Fig. 2c). This panel is a control: the local representation retains some structure but does not reproduce the full expression graph. This partial retention constrains the analyses that follow.

We then asked whether the representation describes the data. Fitted per-gene means and variances track the observed moments closely, and resampling from the fitted parameters reproduces them (mean R > 0.97; Fig. 2d,e). The representation is therefore a generative description that can be resampled, not a lookup table of observed values.

We next tested whether the representation behaves as a smoother. If it were merely smoothing, it would introduce spurious gene–gene correlation: genes that are independent in the observed data would become correlated after neighbourhood averaging. We tested this with a strict null. For each dataset, we simulated counts in which genes are independent by construction, using each gene’s fitted *r* and *b* and the real library sizes, retrained the same NB2D model on the null counts, and computed the same depth-residualised correlation matrix. The statistic is the median absolute correlation over random gene pairs. In all four datasets, the real-minus-null gap is positive and largest for BurstKin (NASC-seq2 0.2063, E14 0.2376, PBMC 0.2491, pancreas 0.2924; Fig. 2f; Supplementary Table 1). Across the six methods compared on the same gene sets, the mean net recovery is 0.2464 for BurstKin, 0.1073 for SAVER, 0.0634 for ALRA, 0.0570 for DCA, 0.0238 for raw and 0.0391 for MAGIC (Fig. 2g). This comparison is a specificity control, not a performance benchmark; SAVER, ALRA, DCA and MAGIC serve as smoothing/imputation baselines in this control. The strict null is simulated data rather than a biological negative control; it tests whether the method invents structure. BurstKin does not invent structure.

We compared NB2D with BP3R, a Beta–Poisson model, and with Poisson and Gaussian objectives under the same features, trunk and training budget. NB2D and BP3R were indistinguishable in held-out score (NASC −1.509 vs −1.516; E14 −0.9177 vs −0.9174 nats per count), whereas Poisson and Gaussian were worse (NASC −1.751 and −1.584; E14 −0.9353 and −0.9337). Mean calibration was similar across objectives (R ≥ 0.966), but variance calibration separated them: the variance-calibration error was 0.112 for NB2D versus 0.141 for BP3R, 0.371 for Poisson and 0.486 for Gaussian on NASC, and 0.152 versus 0.156, 0.169 and 0.597 on E14 (Fig. 2h). The burst likelihood therefore captures variance structure that Poisson and Gaussian objectives miss.

To assess whether *r* and *b* are externally meaningful, we compared them with the NASC-seq2 authors’ pooled 4sU maximum-likelihood burst estimates. *r* ranked consistently with the ML frequency (Spearman rho = 0.925 over 11,538 genes; partial rho = 0.536, 95% CI 0.520–0.553, after controlling for mean expression), and the mean axis was similarly consistent (rho = 0.923). *b* was weaker (rho = 0.626) and attenuated after controlling for mean expression (partial rho = 0.316, 95% CI 0.296–0.336), so we treat the size axis as a consistency check rather than an independent validation (Supplementary Fig. S2; Supplementary Table 2).

These checks establish that the representation preserves structure without manufacturing it. The velocity field is defined separately, as the residual of smoothed unspliced expression from the model’s expected new-RNA level. This residual is a deviation from a fitted generative baseline, not an arbitrary smoothing residual.

### Residual velocity from the local representation

BurstKin’s velocity is the standardised residual of smoothed unspliced expression against the expected new-RNA level. For each selected gene, we compute neighbourhood-smoothed spliced (*Ms*) and unspliced (*Mu*) moments and the unspliced fraction *ratio*(*g*) = Σ*Mu* / (Σ*Mu* + Σ*Ms*). The expected new RNA is *ne* = *r* · *b* · (library_size / target_sum) · *ratio*(*g*), where *r* and *b* are the NB2D effective burst frequency and size. The variance follows the same thinning logic, *Var*[new] = *ne* + *ne*² / *r*, and the velocity is *v* = (*Mu* − *ne*) / √(*Var*[new] + 1). The field is smoothed once with a 0.5 weight on the cell’s own velocity and 0.5 on its kNN mean; the velocity graph is a non-negative centred-cosine graph over the two-hop neighbourhood of the exact-30 graph (Methods; Supplementary Methods S5).

We first tested whether this field recovers directions in the NASC-seq2 data, in which the labelled clusters provide a local test but not an external lineage truth. To convert the cell-level field into cluster-level directions, we build the non-negative centred-cosine velocity graph over each cell’s two-hop neighbourhood, row-normalise it, aggregate the weights into a cluster transition matrix *M*, and compute *E* = *M* / *f*(*b*); an edge is directed when the E ratio is at least 1.3 and |ΔE| > 0.05 (Bergen et al., 2020; Fig. 3b; Methods). The field recovers a coherent fibroblast progression path (C0→C1, E ratio 3.138; C0→C3, 10.523; C3→C1, 5.395), plus weaker links from the cycling states (C5→C2, 1.241, ΔE = 0.105; C4→C0, 1.729, ΔE = 0.065) (Fig. 3a,b). This analysis is a consistency check rather than an external validation because NASC-seq2 has no independent lineage tracing for these clusters. It shows that the representation that satisfied the structure test also produces a biologically plausible local flow.

**Figure 3.**
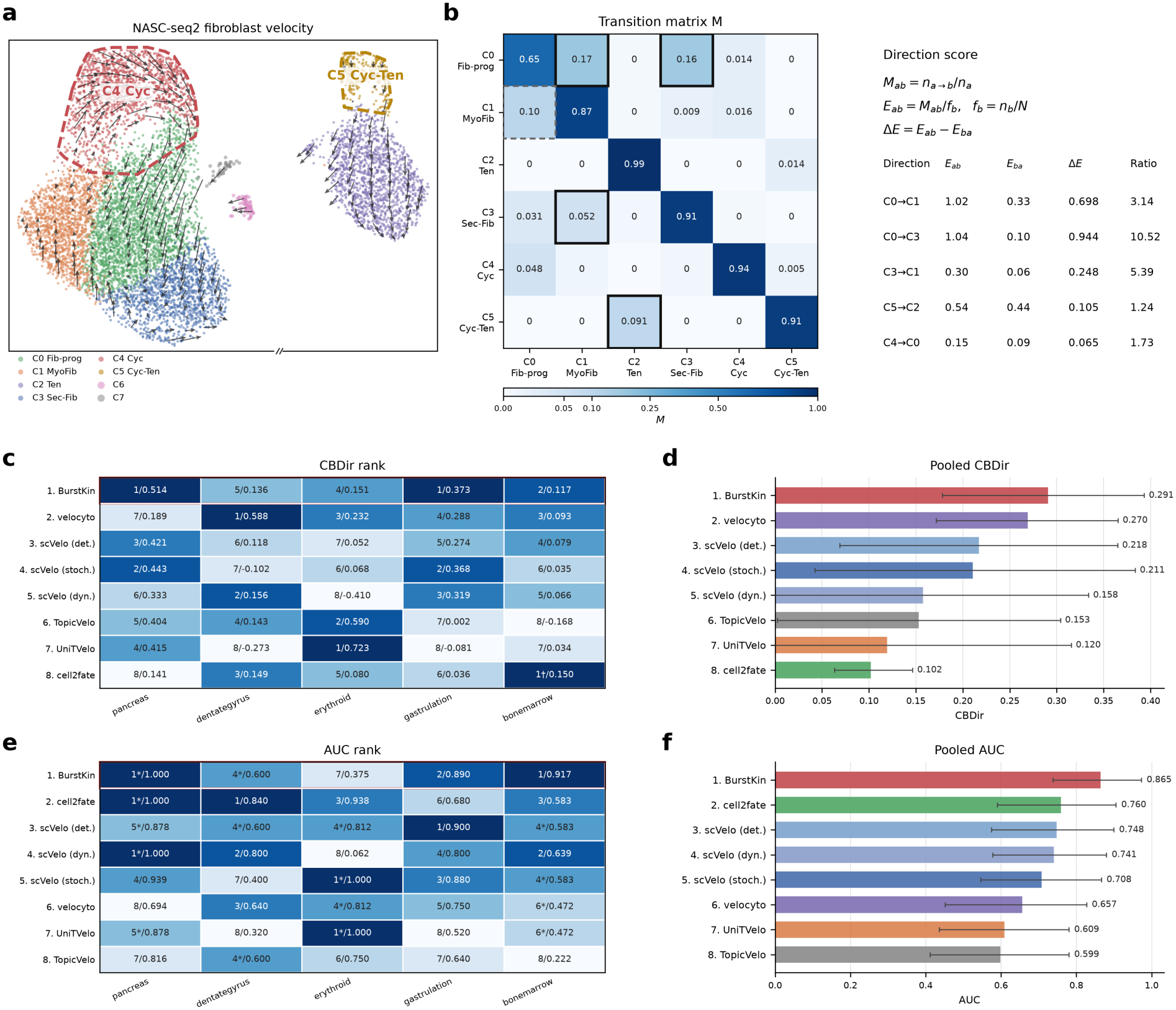
Residual velocity from the local representation recovers known directions. (**a**) NASC-seq2 UMAP with the BurstKin velocity field, coloured by the clusters in Fig. 1a. (**b**) Transition matrix and the five retained NASC edges; C0→C1, C0→C3 and C3→C1 are the main edges, while C5→C2 (ΔE = 0.105) and C4→C0 (ΔE = 0.065) are weaker. (**c**) Per-dataset CBDir rank matrix for eight methods × five datasets; cell text shows the within-dataset rank and value. (**d**) Pooled CBDir across 32 benchmark truth edges; BurstKin 0.2911 (rank 1), velocyto 0.2695 (rank 2). (**e**) Per-dataset AUC rank matrix. (**f**) Pooled AUC across 32 benchmark truth edges; BurstKin 0.8652 (rank 1), cell2fate 0.7598 (rank 2). Per-dataset BurstKin ranks are CBDir 1/5/4/1/2 and AUC 1/4/7/2/1 (pancreas, dentate gyrus, erythroid, gastrulation, bone marrow). Macro AUC (cell2fate 0.8082) and macro CBDir (velocyto 0.2779) are not shown in the figure; see Supplementary Table 12. Error bars in (d) and (f) are 95% edge-bootstrap intervals; values are in Supplementary Table 11.

We next evaluated the velocity field on a benchmark with pre-defined truth edges. We compared BurstKin with seven external methods—scVelo stochastic, deterministic and dynamical, velocyto, UniTVelo, cell2fate and TopicVelo—on five standard datasets (pancreas E15.5, dentate gyrus, erythroid lineage, gastrulation E7.5 and CD34+ bone marrow) using each method’s native pipeline where available, with the caveats in Supplementary Methods S5, and a fixed set of 32 benchmark truth edges. BurstKin ranks first on pooled AUC (0.8652) and pooled CBDir (0.2911; Fig. 3d,f; Supplementary Fig. S3), but the pooled advantage is dataset-dependent. Per-dataset ranks vary from 1 to 7; pancreas, bone marrow and gastrulation drive the aggregate, erythroid is the clear failure (AUC 0.375, rank 7/8; CBDir rank 4/8), and dentate gyrus is intermediate (AUC 0.600, rank 4/8). Macro AUC and macro CBDir (unweighted means of the five per-dataset metrics) favour cell2fate (0.8082 versus 0.7563) and velocyto (0.2779 versus 0.2582), respectively. Edge-bootstrap intervals overlap the closest competitors (pooled AUC 0.865, 95% CI 0.737–0.973; pooled CBDir 0.291, 0.178–0.393), and the paired differences include zero; the pooled advantage is therefore a point estimate, not a statistically significant or universal one. The velocity field is competitive and often best, but this does not imply that every biological direction will be recovered.

### Velocity recovers known lineage directions and identifies a convergence boundary

We next tested BurstKin on a developing embryo, where the truth set can be defined without velocity, and asked whether its velocity field recovers directions. The mouse gastrulation atlas (Pijuan-Sala et al., 2019) provides 89,267 cells, 37 cell types and nine stages. To prevent large stage × cell-type blocks from dominating the field, we use a stratified subsample retaining at most 300 cells per stage × cell-type block, giving 35,605 cells, 34 cell types and nine stages. The BurstKin representation is fitted on this subsample with the same NB2D protocol used above; after gene selection the velocity field uses 2,935 genes.

The truth set is a PAGA topology with 54 undirected edges among the 34 shared cell types. From these, we curated 29 putative known edges from published lineage tracing, marker programmes and atlas annotation, with the full-atlas stage composition as an independent temporal check. No velocity, transition matrix or method ranking was used to define the edges or their orientations; their provenance is in Supplementary Table 3. The truth set is deliberately conservative: it contains canonical early-lineage edges, but also coarse population-level edges and a few lower-confidence directions.

BurstKin recovers 22 of the 29 edges as correct, leaves 5 undirected and calls 2 in the reverse direction (Fig. 4c,d; Supplementary Table 4). The two reversals are the consecutive erythroid maturation edges Erythroid1→Erythroid2 and Erythroid2→Erythroid3; the five undirected edges are low-ratio calls (all below the 1.3 threshold) on coarse or weak branches. These counts were unchanged for E-ratio thresholds between 1.2 and 1.35. The 29-edge result is therefore not uniformly strong. Because the rule is thresholded, we also computed a threshold-free paired AUC on the same 29 edges: BurstKin reaches 0.926 (95% edge-bootstrap CI 0.806–0.999), scVelo deterministic 0.948 (0.856–0.995) and velocyto 0.924 (0.805–0.994), with overlapping intervals. The AUC gap is concentrated in the two erythroid maturation edges; excluding them as a boundary analysis gives 22 correct, 0 reverse and 5 undirected, and raises the AUC to 0.992 (0.957–1.000), the highest among the eight methods on this boundary set (scVelo deterministic 0.984; velocyto 0.978), while the full 29-edge set remains the primary result. Among the eight methods compared on the same 29 edges, BurstKin and velocyto both recover 22 correctly; BurstKin has fewer reverse calls (2 versus 3) and higher precision among directed calls (22/24 = 0.917 versus 22/25 = 0.880). scVelo deterministic recovers 21, scVelo stochastic 20, scVelo dynamical 18, UniTVelo 18, TopicVelo 11 and cell2fate 4 (Fig. 4e; Supplementary Table 5). BurstKin is therefore among the best-performing methods on this truth set and has the highest precision among directed calls, but it is not uniquely best.

**Figure 4.**
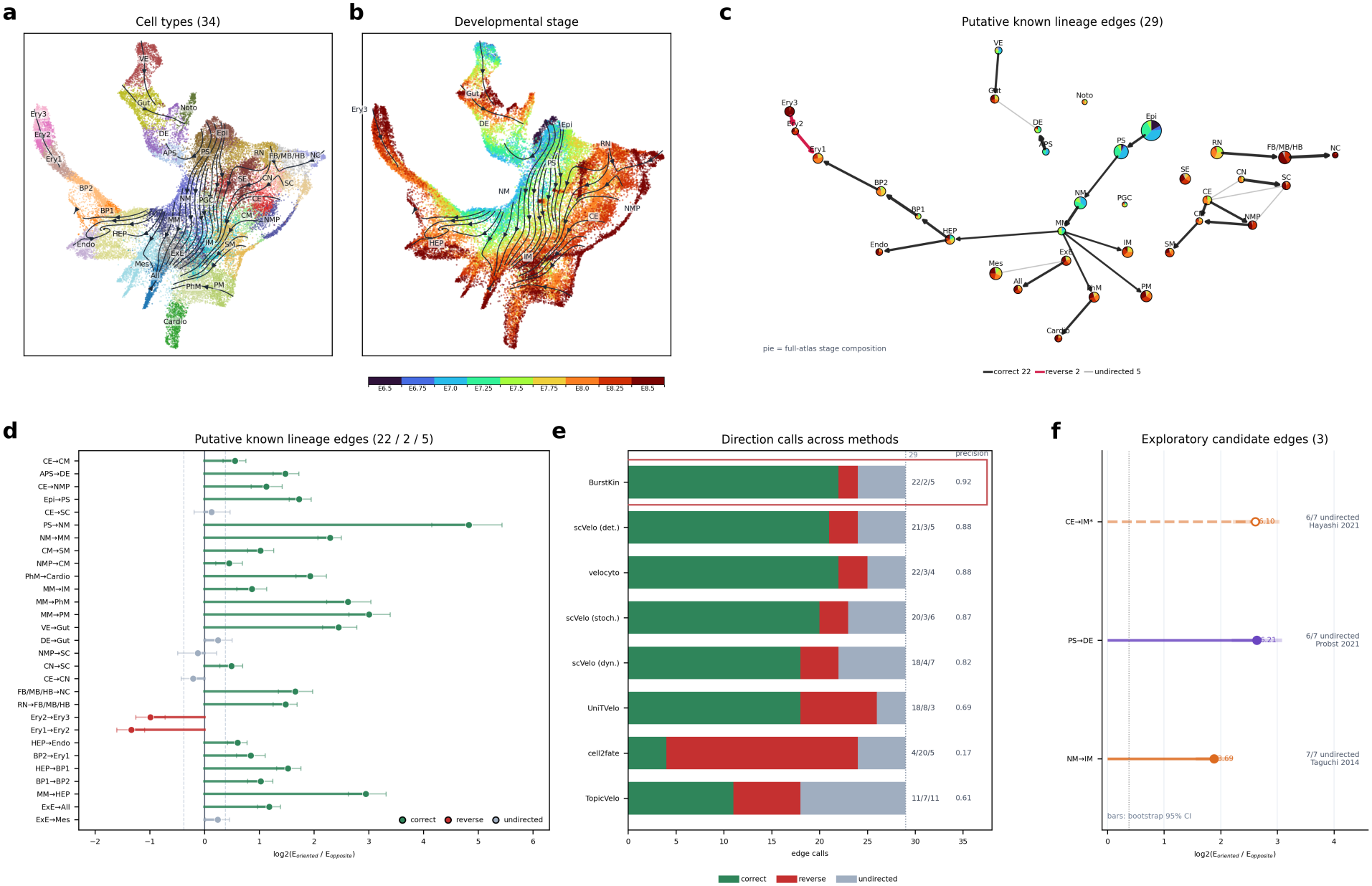
Known lineage edges and a convergence boundary in the gastrulation atlas. (**a**) Cell-type stream of the 35,605-cell subsampled atlas (34 cell types). (**b**) The same atlas coloured by developmental stage (E6.5–E8.5). (**c**) PAGA topology restricted to the 29 putative known edges; node pies show full-atlas stage composition, and edges are coloured by the BurstKin call (correct, reverse, undirected). (**d**) Per-edge truth-oriented log2(E_oriented / E_opposite) with 95% cell-bootstrap intervals for the 29 edges. (**e**) Eight-method comparison on the same 29 edges; numbers are correct/reverse/undirected and the right column is precision among directed calls. (**f**) Three exploratory off-PAGA candidates (NM→IM, PS→DE and CE→IM) with bootstrap 95% intervals and the number of external methods that remain undirected; CE→IM (asterisk) is indirectly supported through NMP→IM. The 29 edges are treated as one putative known set; provenance is in Supplementary Table 3.

The gastrulation field also contains three candidate edges that are absent from the 54-edge PAGA topology: nascent mesoderm→intermediate mesoderm (E ratio 3.69; 95% bootstrap interval 2.94–4.62), primitive streak→definitive endoderm (6.21; 4.56–8.47) and caudal epiblast→intermediate mesoderm (6.10; 4.64–8.20) (Fig. 4f). The first two have independent lineage-tracing support in the literature; the third is indirect, through the neuro-mesodermal progenitor→intermediate mesoderm route. These are exploratory graph calls rather than new lineages. They show where the field proposes a direction absent from the fixed PAGA topology, but the recorder does not show co-clonal enrichment for them, and the external methods leave most of them undirected. We therefore report them in the final panel and exclude them from the known-edge denominator.

One edge illustrates the principal limitation of reading velocity as lineage. The visceral endoderm→gut edge is a prominent field edge: five of eight velocity methods, including BurstKin, call it directed, and all five call it in the same direction. Independent CRISPR-based lineage recording (Chan et al., 2019) shows clonal depletion rather than enrichment between visceral endoderm and gut (observed/expected co-clonality O/E = 0.513 at clone size ≤10; z = −5.86). Because the recorder tests shared ancestry rather than direction, this result does not refute the local arrow; it indicates that two endoderm populations can converge transcriptionally and generate a directed local flow without a bulk clonal transition. We discuss this boundary further in the Discussion.

### QC-niche and within-lineage directions in the Arabidopsis root

The gastrulation dataset is a well-annotated mammalian embryo atlas. To test whether BurstKin transfers to a different system, we analysed the Arabidopsis root tip single-nucleus RNA-seq library SRR12340624 (GSE155304; 5,475 nuclei). We annotated the nuclei into 16 cell types (Methods). The root has a quiescent-centre-like niche (QC) surrounded by adjacent cell types. It is organized around a central root-meristem/SCN hub with tissue-specific branches: the QC is an organizer niche rather than a common ancestor, but root cell types connect to this meristematic hub and show continuous meristematic→elongation→maturation axes (Shahan et al., 2022; Denyer et al., 2019; Strotmann & Stahl, 2021). An expression-derived DPT axis therefore provides a reference ordering for within-lineage progression independent of velocity; it is not a clonal lineage tree. QC arrows describe a niche-to-neighbour relationship, whereas MEM edges describe within-lineage progression; we scored them separately.

For the QC layer, BurstKin produces four directed outward arrows—QC → cortex (early/meristematic), xylem, endodermis ERS+ and vascular initial—and one weak, undirected arrow, QC → LRC/epidermis initial (per-cell ratio 1.2975, just below the 1.3 threshold; Fig. 5d; Supplementary Table 6; Supplementary Fig. S4). The fifth arrow is threshold-dependent and is not enriched over field-permutation controls (Supplementary Table 7). External methods recover subsets of the five arrows, but none matches the four directed BurstKin calls with zero reverses (Fig. 5d; Supplementary Table 7). Because QC arrows describe niche-to-neighbour associations rather than lineage transitions, we treat this panel as descriptive and base the method comparison on the 18 MEM edges. For the MEM layer, on the BurstKin expression-derived DPT axis, the 18-edge state graph gives 17 correct / 0 reverse / 1 undirected for BurstKin; the best external method, scVelo stochastic, gives 11/4/3 (Fig. 5e). The single BurstKin undirected edge is the RootCap early meristem→elongation step (ratio 1.07, below the 1.3 threshold). On the same edges, the threshold-free paired AUC is 1.00 for BurstKin, 0.76 for scVelo stochastic and 0.66 for scVelo deterministic (MEM18); on the 15-edge sensitivity subset it is 1.00, 0.83 and 0.73. The five QC arrows give 1.00 for BurstKin and at most 0.80 for an external method (Supplementary Table 8). Across axis sources, the BurstKin MEM18 AUC ranges from 0.62 (cell2fate axis) to 1.00 (BurstKin axis).

**Figure 5.**
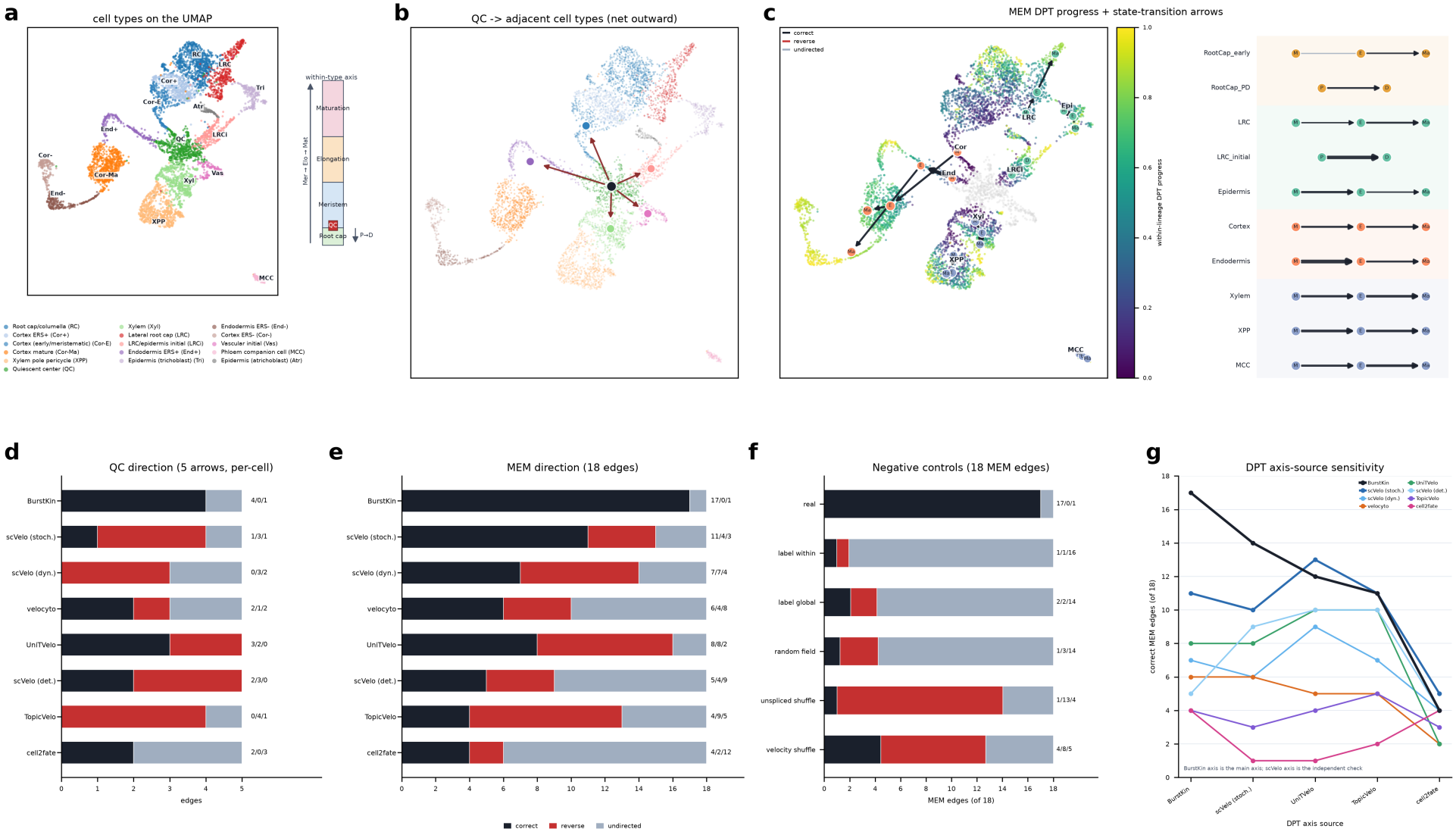
QC-niche and within-lineage directions in the Arabidopsis root. (**a**) UMAP of 5,475 Arabidopsis root nuclei coloured by the 16 cell types. (**b**) Five QC arrows (four directed, one weak) from the niche to adjacent cell types. (**c**) BurstKin expression-derived DPT axis (30-NN) and the 18-edge state graph. (**d**) QC direction completeness for eight methods under per-cell scoring; BurstKin 4/0/1. The fifth BurstKin arrow (QC → LRC/epidermis initial) is weak and not field-specific; per-arrow values for all methods and controls are in Supplementary Table 7. (**e**) 18-edge MEM direction completeness on the BurstKin axis; BurstKin 17/0/1, scVelo stochastic 11/4/3. **(f)** 18-edge MEM negative controls; bars show stacked correct/reverse/undirected mean counts (real 17/0/1); full per-control counts and SDs are in Supplementary Table 7. (**g**) DPT axis-source sensitivity for BurstKin, scVelo stochastic, UniTVelo, TopicVelo and cell2fate.

The MEM result is not a labelling artefact. In the same 18-edge set, the real field gives 17 correct; label shuffling within groups gives 1.0, global label shuffling 2.1, a random field 1.2, unspliced shuffling 1.0 and velocity shuffling 4.5 (Fig. 5f; Supplementary Table 7). The direction is also not an artefact of one axis definition. On the BurstKin 30-NN axis BurstKin scores 17/0/1. On the scVelo-native axis it scores 14/1/3 versus scVelo’s 10/4/4; on the UniTVelo-native axis scVelo is one edge ahead (13 versus 12); on the TopicVelo axis both recover 11 correct, but BurstKin has four reverse calls versus none for scVelo; and the cell2fate axis is too weak to interpret (Fig. 5g). The result is therefore robust on the BurstKin and scVelo axes, scVelo is one edge ahead on the UniTVelo axis, the methods tie on correct TopicVelo calls but BurstKin has more reverse calls there, and the cell2fate axis is not interpretable. We also tested whether CellRank 2.0.7, a common downstream method, changes these direct cluster-level direction calls. After CellRank, BurstKin remains among the highest-performing methods on the combined 29-edge truth and on the Arabidopsis MEM graph, but CellRank does not improve on the direct calls. The common-graph CellRank kernel recovers 21/29 (paired AUC 0.894), versus 22/29 for the direct calls, and the Arabidopsis QC call remained 4/0/1 (AUC 1.00) while the MEM calls were mainly softened to undirected rather than improved (common MEM18 AUC 0.957). CellRank is therefore a downstream consistency check; the direct transition matrix remains the primary cluster-level summary. Per-kernel counts are in Supplementary Table 9; the full comparisons are in Supplementary Figs. S5 and S6.

## Discussion

This study asked whether a local burst model can serve as a reusable representation for single-cell analysis, rather than as a pooled gene-level fit. In NASC-seq2 fibroblasts, pooling underestimated cell-type-restricted burst frequency; a local NB2D representation recovered a higher local frequency while retaining structure without manufacturing gene–gene correlation (Figs. 1, 2). The same representation yielded a residual velocity field that ranked first on pooled AUC and CBDir across five benchmarks and recovered 22 of 29 gastrulation edges and 17 of 18 Arabidopsis MEM directions, although not on every dataset or metric (Figs. 3–5). Across 12 primary tasks—ten per-dataset benchmark rankings plus two atlas-scale AUCs—BurstKin had the lowest mean rank among the eight methods (2.6/8; 2.0/8 after excluding erythroid).

The representation is not a molecular fit. *r* and *b* are effective coordinates; molecular kon, koff and ksyn are not identifiable from a single count. The strict null is simulated, and the representation retains only part of the observed kNN structure, so it supports specificity rather than full expression reconstruction. Velocity performance is dataset-dependent: macro AUC favours cell2fate, macro CBDir favours velocyto, and the 29-edge AUC favours scVelo deterministic. The truth sets are curated, the Arabidopsis comparison uses one root library, and a directed velocity edge describes local transcriptional flow, not clonal ancestry (Chan et al., 2019).

The contribution is not universal superiority. It is a cell-resolved local burst representation that supplies a common mean and variance for the expression readout, a residual baseline for velocity, and a shared representation for transition analyses, together with a cross-scale evaluation that makes its boundaries explicit. Previous benchmarks have shown that no single velocity method is best across datasets and metrics (Luo et al., 2026; Wu et al., 2026; Ancheta et al., 2026). Within that landscape, BurstKin contributes a cross-scale balance: it remains competitive from benchmark-scale datasets to atlas-scale settings while its failure modes remain visible. Per-task ranks are in Supplementary Table 10.

The impact is methodological and practical. It changes the unit of analysis from a gene-level pooled fit to a per-cell representation shared by three tasks that are usually run separately; it provides an evaluation template based on a specificity control, fixed truth edges and cross-scale ranks; and it is released as a reproducible, open implementation. The main application is developmental atlases and cell-state transitions, where cell-type-restricted expression is the signal of interest.

## Methods

### Data sources and preprocessing

The datasets, accessions and uses are listed in Supplementary Table 13; full preprocessing is in Supplementary Methods S1 and S2. NASC-seq2 mouse tail fibroblasts used new RNA as the unspliced channel and old RNA as the spliced channel. E14 mESC, PBMC and pancreas E15.5 were used for the representation benchmark; pancreas, dentate gyrus, erythroid, gastrulation E7.5 and CD34+ bone marrow were used for the velocity benchmark. The gastrulation full atlas and its subsample are described below. The Arabidopsis root dataset is GSE155304 (Farmer et al., 2021); we used library SRR12340624 (5,475 nuclei), one of five sNucRNA replicates, because it retained sufficient unspliced reads (cell-type annotation in Supplementary Table 14). For each dataset, velocity analyses used an exact 30-nearest-neighbour graph on 2,000 highly variable genes and 50 principal components, a 200-neighbour feature graph and 30-neighbour moments; the velocity graph is built over its two-hop neighbourhood. Representation fits (Fig. 2) used the same 2,000-HVG graph and 200-neighbour features as the velocity fits. UMAP coordinates were used only for display and for CBDir.

### NB2D representation and residual velocity

The 31-element feature vector summarises the gene’s expression in the cell’s feature neighbourhood (200 neighbours for both representation and velocity fits): log1p of the count-space mean and standard deviation, ten quantiles of log1p expression, the distance-weighted mean, standard deviation and ten quantiles of log1p expression, the z-score of log library size, the gene’s expressing-cell fraction, and five shape statistics (zero fraction, log1p Fano factor, log1p squared coefficient of variation, signed log1p skewness and signed log1p excess kurtosis). A shared trunk of three 32-unit linear layers, with softplus after the first two and a linear third layer, feeds a two-neuron output head that returns log r and log b. The observation model is the negative-binomial steady state of a bursty birth–death process (Peccoud & Ycart, 1995; Raj et al., 2006). With *r* the effective burst frequency and *b* the effective burst size, the probability of observing *n* counts at the target library size is *P*(*n*; *r*, *b*) = Γ(*n* + *r*) / [*n*! Γ(*r*)] · *b*ⁿ / (1 + *b*)ⁿ⁺ʳ, with normalised mean *mu*(norm) = *r* · *b*, normalised variance *r* · *b* · (1 + *b*), count-scale mean *mu* = *mu*(norm) · *L* / *T*, and count-scale variance *mu* + *mu*² / *r*, where *L* is the cell library size and *T* the median library size; the loss combines the negative log-likelihood, an L2 penalty and a Jacobian smoothing penalty on log mu and log r. Training uses 600 steps, Adam with learning rate 3 × 10⁻³ and weight decay 10⁻⁴, cosine annealing to 10⁻³, 200 genes and 200 cells per step, stratified gene sampling by expressing-cell fraction, a gene-level expressing-cell fraction threshold and a per-batch nonzero-rate threshold of 0.01. The fit is amortised across cells and genes.

Representation and velocity fits use the same graph and training settings: all filtered genes, a 2,000-HVG graph, 200-neighbour features, the exact-30 graph, a gene-level expressing-cell fraction threshold of 0.02, 600 steps and seed 0. The model class is identical, and fits are per dataset; NASC-seq2 uses one fit for both readouts. On NASC-seq2, swapping the fits preserved the reported directions and structure metrics, with one threshold-boundary change (Supplementary Table 15). *r* and *b* are effective values, not molecular rates (Supplementary Fig. S7); full fitting details and the three-parameter Beta–Poisson comparator used in Fig. 2h are in Supplementary Methods S3. The expression readout is the model mean on the normalised scale; correlation residuals and the strict-null construction are in Supplementary Methods S4.

For each selected gene, neighbourhood-smoothed spliced (*Ms*) and unspliced (*Mu*) moments give *ratio*(*g*) = Σ*Mu* / (Σ*Mu* + Σ*Ms*). The expected new RNA is *ne* = *r* · *b* · (library_size / target_sum) · *ratio*(*g*), where *library_size* is the cell’s total count and *target_sum* the median library size, with *Var*[new] = *ne* + *ne*² / *r* and velocity *v* = (*Mu* − *ne*) / √(*Var*[new] + 1). The field is smoothed as 0.5 *v* + 0.5 × kNN mean, and the velocity graph is a non-negative centred-cosine graph over the two-hop neighbourhood of the exact-30 graph. Genes require detection in both spliced and unspliced layers, at least 20 shared counts, finite positive *r* and *b*, cross-scale R² > 0.01 and a direction score gamma > 0.01; the selected set is capped at 4,000 genes by cross-cell velocity standard deviation. The gate is deliberately evaluated across scales: *Mu* is median-normalised, whereas *ne* retains the cell’s library size. The R² therefore tests whether the absolute-count expectation tracks the normalised profile better than the gene mean; genes whose residual is dominated by the per-cell depth/unspliced fraction fail this check and are excluded. Retained genes use the raw residual defined above; the derivation is in Supplementary Methods S5.

### Transition scoring, benchmarks and truth sets

Let *G* be the non-negative centred-cosine velocity graph: for each cell i and each cell j in its two-hop neighbourhood on the exact-30 graph, *G*[*i*, *j*] = max(0, *r*(*v*(*i*), *Ms*(*j*) − *Ms*(*i*))), where *r* is the Pearson correlation across genes, following the scVelo velocity-graph construction (Bergen et al., 2020); values are clipped at 1. Each row is normalised to sum to one; rows with zero total weight are left empty. For a cluster pair (a, b), *M*[*a*, *b*] = Σ(*i*∈*a*) Σ(*j*∈*b*) *G*[*i*, *j*] / Σ(*i*∈*a*) Σ(*j*) *G*[*i*, *j*] is the row-normalised transition mass, and *f*(*b*) is the fraction of cells in b. The enrichment is *E*[*a*, *b*] = *M*[*a*, *b*] / *f*(*b*). This graph-based definition is used for all main-text transition comparisons, including the root QC and MEM panels. An edge is directed when max(*E*[*a*, *b*], *E*[*b*, *a*]) / min(*E*[*a*, *b*], *E*[*b*, *a*]) ≥ 1.3 and |*E*[*a*, *b*] − *E*[*b*, *a*]| > 0.05; otherwise it is undirected. A directed edge is correct if it agrees with the truth orientation and reverse otherwise. The five benchmark datasets use 32 fixed truth edges defined before the comparison; AUC uses the oriented log ratio against its reverse, and CBDir uses the cosine similarity between a source cell’s velocity and its displacement to target-cluster neighbours. AUC and CBDir are threshold-free ranking metrics; the E-ratio and |ΔE| thresholds apply only to cluster-level directed calls. For every cluster-level edge set (the 29 gastrulation edges, the Arabidopsis QC/MEM18/MEM15 sets and the CellRank kernels), the paired AUC uses *s* = log(*E*(*a*, *b*) / *E*(*b*, *a*)) on truth-oriented E and is the probability that a truth-oriented score exceeds its reverse, with 1,000 edge-bootstrap draws (seed 20261120). Pooled values concatenate the 32 edges; macro values are the unweighted mean of the five per-dataset metrics, so datasets with more evaluable edges do not dominate. Aggregate performance is summarized by the mean rank over 12 primary tasks in Supplementary Table 10, with equal weight per task: the ten benchmark tasks are per-dataset AUC and CBDir rankings (five datasets × two metrics), not pooled or macro values; the gastrulation 29-edge and Arabidopsis MEM18 AUCs are the remaining two tasks. The erythroid-excluded value drops the two erythroid benchmark tasks (10 tasks). The MEM15 and QC AUCs are reported separately and are not included in the mean. It is descriptive, not a significance test. Per-dataset, macro and uncertainty values are in Supplementary Tables 11 and 12. The NASC-seq2 edges are a local consistency check, not an external truth set.

The gastrulation atlas contains 89,267 cells, 37 cell types and nine stages. The main analysis uses a stratified subsample retaining at most 300 cells per stage × cell-type block (35,605 cells, 34 cell types). PAGA at threshold 0.23 defines 54 undirected edges; 29 putative known edges were curated from published lineage tracing, marker programmes and atlas annotation, without velocity, transition matrix, CellRank output or method ranking. The full-atlas stage composition was used only as an independent temporal check; provenance is in Supplementary Table 3 and Supplementary Methods S6. The full atlas is used only as descriptive sensitivity (Supplementary Fig. S8). The Arabidopsis root was annotated into 16 cell types; QC and MEM edges were scored with the same status rule. Annotation, controls and axis-source fairness are in Supplementary Methods S7 and Supplementary Table 7.

### CellRank downstream analysis

CellRank 2.0.7 was run as a downstream check with VelocityKernel(xkey=“Ms”, vkey=“velocity”, conn_key=“connectivities”, backward=False), model=“deterministic”, similarity=“correlation” and softmax_scale=None, on a common exact-30 graph; the external methods were also run on their native graphs where available, and TopicVelo used a precomputed transition matrix. No terminal-state or fate-probability analysis was performed. Counts were re-scored against the independent 29-edge truth; per-kernel counts and reproduction details are in Supplementary Methods S8 and Supplementary Table 9.

### Statistics and reproducibility

All analyses use seed 0 unless stated otherwise. The benchmark uses each method’s native pipeline where available (caveats in Supplementary Methods S5) and the fixed 32-edge truth set. The known-edge bootstrap uses 1,000 cell draws (seed 20261120), the candidate-edge bootstrap 1,000 draws, the cluster-label permutation 500 draws and the strict-null simulation seed 111. Full commands, environments, seeds and input hashes are in Supplementary Methods S10 and Supplementary Table 16. The code and processed datasets are available as described under Data and code availability.

## Author contributions

Yuan-Ming Zhang: funding acquisition; writing—review and editing; supervision; project administration. Qigang Li: Conceptualization; investigation; writing—original draft; formal analysis; validation; methodology; software.

## Funding

This research was funded by the National Natural Science Foundation of China (32470657; 32270673).

## Conflict of interest

The authors declare no conflicts of interest.

## Data and code availability

### Data availability

Processed datasets, result tables and figure source data generated in this study are available at https://github.com/liqg/burstkin_paper_open. Public dataset sources and accessions are listed in Supplementary Table 13 and described under Data sources and preprocessing.

## Code availability

The BurstKin package is available at https://github.com/liqg/burstkin; the manuscript analysis code is available at https://github.com/liqg/burstkin_paper_open. The full reproducibility manifest is in Supplementary Table 16.

## Supplementary information

The Supplementary Information contains Supplementary Methods S1–S10, Supplementary Figures S1–S8 and Supplementary Tables 1–17. It is provided as a separate PDF.

## Notes

### Competing Interest Statement

The authors have declared no competing interest.

