## Supplementary_Information for "BurstKin: a local burst-model representation for RNA velocity"

**Correspondence**: ∗Yuan-Ming Zhang, College of Plant Science and Technology, Huazhong Agricultural University, Wuhan 430070, China. E-mail: soyzhang@mail.hzau.edu.cn


---

#### Table of contents



- Supplementary Methods
  - S1. Data sources and dataset usage
  - S2. Preprocessing, graphs and neighbourhoods
  - S3. The NB2D local representation
  - S4. The fitted mean and the strict null
  - S5. Residual velocity and benchmark metrics
  - S6. Gastrulation atlas and PAGA truth
  - S7. Arabidopsis root QC and MEM directions
  - S8. CellRank downstream analysis
  - S9. Controls, ablations and sensitivity
  - S10. Software, reproducibility and random seeds
- Supplementary Figures S1–S8
- Supplementary Tables 1–17
- Supplementary Notes 1–3



---

#### Supplementary Methods

##### S1. Data sources and dataset usage

All datasets analysed here are public. The dataset inventory is Supplementary Table 13.

**NASC-seq2** (mouse tail fibroblasts; 4sU new/old RNA; Sandberg lab; GitHub `sandberg-lab/NASC-seq2`) is the primary representation and NASC velocity dataset. It supplies 8,789 cells after filtering and 14,642 filtered genes. The new-RNA channel is treated as unspliced and the old-RNA channel as spliced, following the dataset convention. NASC-seq2 is used in Figs. 1, 2 and 3a,b. It has no independent lineage tracing for the fibroblast clusters; its velocity analysis is a consistency check, not external validation.

**E14 mESC** (mouse embryonic stem cells; GEO GSM4017119; 10x Chromium v2) supplies 1,526 cells after filtering and 12,062 filtered genes. It is used in the strict-null specificity comparison (Fig. 2f,g; Supplementary Table 1), in the orthogonal intron-seqFISH sensitivity of Shah et al. (2018) (Supplementary Fig. S2; Supplementary Table 2) and in the E14 heterogeneity panel (Supplementary Fig. S1). The NB2D effective parameters are also compared with the NASC-seq2 4sU ML estimates at rank level. These are consistency analyses, not molecular validation; the heterogeneity clusters are display-only and were not used in the NB2D fit.

**PBMC** (human peripheral blood mononuclear cells; 10x Genomics 10k PBMC, Chromium X, intron) supplies 11,728 cells after filtering and is used in the strict-null specificity comparison. **Pancreas E15.5** (mouse developing pancreas; scVelo/veloBench object, 3,696 cells) is used in the strict-null comparison and in the five-dataset velocity benchmark.

The five velocity benchmark datasets are pancreas E15.5 (3,696 cells; Bastidas-Ponce et al., 2019), dentate gyrus (scVelo 10X43_1, 2,930 cells; Hochgerner et al., 2018), erythroid lineage (9,815 cells; Tusi et al., 2018), gastrulation E7.5 (7,202 cells) and human CD34+ bone marrow (5,780 cells; Setty et al., 2019). The first four and the E7.5 subset are distributed with scVelo/veloBench. The E7.5 subset is a 7,202-cell subset of the Pijuan-Sala atlas, not the full atlas used in Fig. 4.

The **gastrulation full atlas** (Pijuan-Sala et al., 2019) contains 89,267 cells, 53,801 genes, 37 cell types and nine stages (E6.5–E8.5). The subsampled atlas retains at most 300 cells per stage × cell-type block, giving 35,605 cells, 34 cell types and nine stages. The subsampled atlas is the main figure scale; the full atlas is used only for descriptive sensitivity (Supplementary Fig. S8).

The **Arabidopsis root** dataset is GSE155304 (Farmer et al., 2021), library SRR12340624, with 5,475 nuclei; this is one of five sNucRNA replicates and was selected for sufficient unspliced reads. We annotated the nuclei into 16 cell types by merging adjacent Leiden clusters of the same major type and retaining marker- or ERS-distinct states; the cluster-to-cell-type mapping is in Supplementary Table 14. The dataset is used in Fig. 5 and Supplementary Figs. S4 and S6.

#### S2. Preprocessing, graphs and neighbourhoods

For each dataset, velocity analyses used an exact 30-nearest-neighbour graph on 2,000 highly variable genes and 50 principal components. In velocity fits, the 200-neighbour feature graph is used for the 31-dimensional features; the 30-neighbour graph is used for the velocity moments, and the velocity graph is built over its two-hop neighbourhood. The velocity graph is built once per dataset and reused across the velocity steps. Representation fits used the same 2,000-HVG graph and 200-neighbour features (Supplementary Methods S3). UMAP is computed from the same graph and is used only for display and for CBDir; it does not define the graph.

The 31 features per cell–gene pair are: log1p of the count-space mean and standard deviation (2); ten quantiles of log1p expression (10); distance-weighted mean and standard deviation of log1p expression (2); ten distance-weighted quantiles of log1p expression (10); z-score of log library size (1); gene expressing-cell fraction (1); zero fraction in count space (1); log1p Fano factor (1); log1p squared coefficient of variation (1); signed log1p skewness (1); signed log1p excess kurtosis (1). The distance weights use a Gaussian kernel with sigma = 1.0 on the feature graph distances.

The NASC-seq2 cluster labels are Leiden clusters at resolution 0.55 on the exact-30 graph, mapped to C0–C7 and renumbered by size. C6 (pericyte/mural) and C7 (low quality) are excluded from the marker and refit panels. The E14 mESC heterogeneity panel uses the canonical E14 graph and Leiden resolution 1.0; its five clusters are likewise display-only. Cluster labels are not used to train the representation.

#### S3. The NB2D local representation

The NB2D observation model is the negative-binomial steady state of a bursty birth–death process (Peccoud & Ycart, 1995; Raj et al., 2006). With $r$ the effective burst frequency (bursts per mRNA lifetime) and $b$ the effective burst size (transcripts per burst), the probability of observing $n$ counts at the target library size is

$$P(n; r, b) = \Gamma(n + r) / [n!\, \Gamma(r)] \cdot b^{n} / (1 + b)^{n+r}$$

with normalised mean $mu(\text{norm}) = r \cdot b$ and normalised variance $mu(\text{norm}) + mu(\text{norm})^2 / r = r \cdot b \cdot (1 + b)$. At count scale,

$$mu = mu(\text{norm}) \cdot L / T$$

and

$$\text{Var} = mu + mu^2 / r$$

where $L$ is the cell library size and $T$ the median library size. The network has a shared trunk (31 → 32 → 32 → 32; softplus after the first two linear layers and a linear third layer) and a two-neuron output head (`log r`, `log b`). The loss is the negative log-likelihood plus an L2 penalty and a Jacobian smoothing penalty on `log mu` and `log r`:

$$\text{loss} = \text{NLL} + \lambda(\text{L2}) \cdot \text{mean}[(\log mu)^2 + (\log r)^2] / 2 + \lambda(\text{smooth}) \cdot \text{mean}[\|\partial \log mu / \partial x\|^2 + \|\partial \log r / \partial x\|^2]$$

with $\texttt{lambda\_L2} = 10^{-4}$ and $\texttt{lambda\_smooth} = 10^{-4}$. Training uses 600 steps, Adam with learning rate $3 \times 10^{-3}$ and weight decay $10^{-4}$, cosine annealing to $10^{-3}$, 200 genes × 200 cells per step, stratified gene sampling by expressing-cell fraction, a gene-level expressing-cell fraction threshold, and a per-batch nonzero-rate threshold of 0.01. The target sum is `median(library_size)`, fixed before training. The network is applied to every cell–gene pair after training; no per-cell or per-gene refitting is performed.

The representation and velocity fits use the same graph and training settings: all filtered genes, a 2,000-HVG graph, 200-neighbour features, the exact 30-nearest-neighbour graph, a gene-level expressing-cell fraction threshold of 0.02, 600 steps and seed 0. The model class and readout are identical, and fits are per dataset; NASC-seq2 uses one fit for both readouts. On NASC-seq2, swapping the fits preserved the reported directions and structure metrics, with one threshold-boundary change (Supplementary Table 15).

NB2D differs from the three-parameter Beta–Poisson model (BP3) in how the rates are represented. BP3 uses `kon` (promoter on rate), `koff` (off rate) and `ksyn` (synthesis rate); its effective burst frequency and size are

$$r = \text{kon} \cdot \text{koff} / (\text{kon} + \text{koff})$$

$$b = \text{ksyn} / \text{koff}$$

so the mean is `r b`. NB2D fits $r$ and $b$ directly as a two-parameter local representation. The two models therefore share the same effective $r$ and $b$ interpretation; their numerical values are model-specific. BP3R is used only as a model-family comparator in Fig. 2h. These are effective values, not molecular rate estimates. A single cell–gene count is one draw; the molecular `kon`, `koff` and `ksyn` are not identifiable from that draw alone (Grima & Esmenjaud, 2024; Gu et al., 2025). In a synthetic NB2D simulation with smooth $r$ and $b$ along a latent axis, the representation recovered `log mu` (within-gene Pearson 0.98), `log r` (0.81) and `log b` (0.58) on held-out cells. When $r$ was independent of the local manifold, `log mu` remained at 0.93 but `log r` fell to 0.02. In a Beta–Poisson burst simulation, the readout recovered `log mu` at 0.90, `log r` at 0.84 and `log b` at 0.62. Within-gene permutation nulls were centred at zero (q95 $\leq$ 0.013; empirical $p = 0.048$, the minimum attainable with 20 permutations). These are idealized checks of the representation, not molecular parameter recovery (Supplementary Fig. S7).

At rank level, $r$ was consistent with the NASC-seq2 authors’ pooled 4sU ML estimates (Spearman rho = 0.925, n = 11,538 genes; partial rho = 0.536, 95% CI 0.520–0.553, after controlling for mean expression), and the mean axis was similarly consistent (rho = 0.923). $b$ was weaker (rho = 0.626; partial rho = 0.316, 95% CI 0.296–0.336) but remained positive; the size axis is therefore a consistency check, not an independent validation (Supplementary Fig. S2; Supplementary Table 2).

#### S4. The fitted mean and the strict null

The fitted mean is $mu(\text{norm}) = r \cdot b$ on the normalised scale. For gene–gene correlations, we compute $\text{log1p}(mu(\text{norm}))$, residualise on a cubic B-spline basis of log1p(library_size) with six interior knots, and take Pearson correlations of the residuals. The same residualisation is applied to raw, MAGIC, SAVER, DCA and ALRA. Gene selection uses 3,000 genes with the largest variance of $\text{log1p}(mu(\text{norm}))$ among genes with mean $mu(\text{norm}) > 0.05$, excluding ribosomal genes and genes above the 99th percentile of mean count, unioned with expressed cell-cycle genes; 2,830–2,943 genes per dataset.

The strict null is constructed per dataset. For each gene, we use its fitted $r$ and $b$ and the real library sizes to simulate independent negative-binomial counts:

$$X(\text{null}) \sim \text{NB}(r, p = r / (r + mu))$$

$$mu = r \cdot b \cdot \text{library\_size} / T$$

Genes are independent by construction. We retrain NB2D on the null counts with the same protocol, recompute the residualised correlations, and take the median absolute correlation over random gene pairs. The real-minus-null gap is the net recovery. The null is a specificity test, not a biological negative control; it answers whether a method manufactures correlation. The four datasets and gene sets are summarised in Supplementary Table 1; the null design is described here. The representative real and null pairs are *Cisd2–Gsr* and *Rer1–Trappc4*.

The strict-null controls are summarised in Supplementary Table 1.

#### S5. Residual velocity and benchmark metrics

For each selected gene, we compute the neighbourhood-smoothed spliced and unspliced moments $Ms$ and $Mu$ with per-layer median normalisation, and the unspliced fraction

$$\text{ratio(g)} = \Sigma\text{Mu} / (\Sigma\text{Mu} + \Sigma\text{Ms} + 1\text{e}{-10})$$

The expected new RNA and variance are

$$\text{ne} = r \cdot b \cdot (\text{library\_size} / \text{target\_sum}) \cdot \text{ratio(g)}$$

$$\text{Var[new]} = \text{ne} + \text{ne}^2 / r$$

$$v = (Mu - \text{ne}) / \sqrt{(\text{Var[new]} + 1)}$$

The variance follows binomial thinning. If total RNA has mean $mu$ and variance $mu + mu^2\ c$, thinning at fraction $rho$ gives $Var[\text{new}] = rho\ mu + rho^2\ mu^2\ c = ne + ne^2\ c$; there is no additional $1/rho$ factor. Candidate genes require detection in both layers, at least 20 shared spliced+unspliced counts, and finite positive $r$ and $b$. The gene gate is cross-scale $R^2 > 0.01$ and a direction score gamma $> 0.01$ (the slope of per-cell normalized smoothed unspliced on per-cell normalized smoothed spliced expression), with a cap of 4,000 genes ranked by cross-cell velocity standard deviation. The field is smoothed with $0.5\ v + 0.5 \times$ kNN mean; the velocity graph is a non-negative centred-cosine graph over the two-hop neighbourhood of the exact-30 graph.

The gate is evaluated across scales by design. $Mu$ is median-normalised, whereas $ne = r \cdot b \cdot (\text{library\_size} / \text{target\_sum}) \cdot ratio(g)$ retains the cell’s library size; consequently $ne/Mu$ is proportional to the per-cell total/unspliced depth ratio $n(i)/u(i) = 1/f(i)$. The $R^2$ gate therefore asks whether the absolute-count expectation co-varies with the normalised observed profile better than the gene mean. Low or negative $R^2$ identifies genes whose residual is dominated by the per-cell depth/unspliced fraction; their velocity direction is not determinable and they are excluded. For retained genes the velocity uses the raw residual defined above. The model’s `target_sum` is fixed to `median(library_size)`, so the null and the moments share a global depth reference.

For a cluster pair (a, b), the transition enrichment is

$$E[a, b] = M[a, b] / f(b)$$

where $M$ is the row-normalised transition mass and $f(b)$ the fraction of cells in b. The status rule is $\max(E)/\min(E) \geq 1.3$ and $|E[a, b] - E[b, a]| > 0.05$; there is no $\max(E) \geq 1$ floor. A directed edge is correct if it agrees with the truth orientation, reverse otherwise; an edge that does not meet the rule is undirected. This rule is used for Fig. 4, Fig. 5 and the benchmark summaries.

AUC is computed from paired edge scores: for each truth edge, the oriented log ratio `log(E_truth_src,truth_dst / E_truth_dst,truth_src)` is positive and its reverse is negative; AUC is the probability that a positive score exceeds a negative score. Pooled AUC concatenates the 32 edges across the five datasets; per-dataset AUC is computed within each dataset, and macro AUC is the unweighted mean of the five per-dataset AUCs. CBDir scores each cell in the source cluster by the mean cosine similarity between its velocity embedding and the displacements to its neighbours in the target cluster; the edge score is the mean over source cells, and the dataset score is the mean over edges. Pooled CBDir is the mean over the 32 edges; macro CBDir is the mean of the five per-dataset values. cell2fate has 31 evaluable CBDir edges because one bone-marrow edge has no target neighbour in its latent graph. Per-dataset ranks are within-dataset; ties are marked with an asterisk.

Benchmark caveats: velocyto has no official UMAP, so its main CBDir uses the common exact-30 UMAP; its native t-SNE CBDir is a sensitivity (pooled 0.1946 versus 0.2695 on the common UMAP). TopicVelo uses the field graph as its main readout; its native transition-matrix projection is a sensitivity (pooled AUC 0.3408 versus 0.5986). cell2fate is evaluated on its latent-module scaffold, not a native UMAP. These choices can change absolute values but not the pooled ranking reported in the main text.

Uncertainty is quantified by a stratified edge bootstrap within dataset (10,000 draws, with the same resampled edges for all methods) and by dataset resampling for aggregate ranks. For the five benchmark datasets, the aggregate is the mean of the per-dataset AUC and CBDir mean ranks; the 12-task cross-scale aggregate is defined in Supplementary Table 10. Pooled AUC is 0.865 (95% interval 0.737–0.973) and pooled CBDir is 0.291 (0.178–0.393); paired differences to the closest competitors include zero, and the mean-rank aggregates do not separate BurstKin from cell2fate on AUC. The intervals are descriptive, not a claim of significant superiority (Supplementary Table 11).

#### S6. Gastrulation atlas and PAGA truth

The full atlas contains 89,267 cells, 53,801 genes, 37 cell types and nine stages (E6.5–E8.5). The subsampled atlas retains at most 300 cells per stage × cell-type block. The cap prevents the largest blocks (for example epiblast and haematoendothelial progenitors) from dominating the field, the embedding and the transition matrix. The subsampled atlas is used for the main figure; the full atlas is used only for descriptive sensitivity (Supplementary Fig. S8). The full-atlas field used the current BurstKin 0.2.0 protocol and 3,669 velocity genes; it yielded 22 correct, 2 reverse and 5 undirected calls on the 29 known edges, versus 22/2/5 in the current subsampled-atlas field. The 29-edge status was concordant for 25 edges; the full-atlas root Epiblast→Primitive Streak was above the direction threshold (E ratio 2.251). An independent pure-native external-method benchmark on the same 89,267-cell atlas is reported in Supplementary Table 17.

PAGA on the 34 shared cell types defines 54 undirected edges at the published threshold (0.23). From these, 29 known edges were curated from published lineage tracing, marker programmes and atlas annotation. The remaining 25 edges had no truth direction and were excluded from scoring; giving them a direction is not equivalent to an error. The full 54-edge table with citations and stage consistency is Supplementary Table 3.

The curation rules were: (i) use published lineage tracing, marker programmes and atlas annotation to define the edge class and direction; (ii) use full-atlas stage composition only as an independent temporal check; (iii) keep the literature direction when literature and stage conflict; (iv) do not promote stage-only edges to truth; (v) do not use any velocity field, transition matrix, CellRank output, CBDir or method ranking in the definition. The 29 known edges are treated as one primary set in the main figure and in all evaluations; the supplementary table marks them as primary and the remaining 25 as excluded.

The three exploratory candidates are nascent mesoderm→intermediate mesoderm, primitive streak→definitive endoderm and caudal epiblast→intermediate mesoderm. They are off-PAGA calls, not part of the 29 known edges. The 95% intervals are from 1,000 cell-bootstrap draws. Cluster-label permutation (500 draws) gives $p = 0.002$ for all three; leave-one-stage-out keeps the direction; target-programme gene drop does not collapse the candidates. The caudal epiblast→intermediate mesoderm candidate is indirect through the neuro-mesodermal progenitor→intermediate mesoderm route. The recorder (GSE117542) does not show co-clonal enrichment for these candidates; they are exploratory graph calls, not new lineages.

#### S7. Arabidopsis root QC and MEM directions

The Arabidopsis root dataset is GSE155304 (Farmer et al., 2021; library SRR12340624), with 5,475 nuclei. We annotated the nuclei into 16 cell types by merging adjacent Leiden clusters of the same major type and retaining marker- or ERS-distinct states; the QC class comprises clusters 11 and 12, and the cluster-to-cell-type mapping is in Supplementary Table 14. The root is a single-organ root-meristem hierarchy with a central SCN hub; the QC is an organizer niche, not a common ancestor. DPT is used only to order within-lineage progression, not to infer QC ancestry or clonal lineage (Shahan et al., 2022; Denyer et al., 2019; Strotmann & Stahl, 2021). ERS+ and ERS− label the high and low components of an environment-regulated-state module score within a major type. The five QC arrows are QC→cortex (early/meristematic), QC→xylem, QC→endodermis ERS+, QC→LRC/epidermis initial and QC→vascular initial; the LRC/epidermis-initial arrow is weak under per-cell scoring.

The MEM layer uses the 18-edge state graph along the primary DPT axis; all 18 edges are primary, and the 15-edge subset is a sensitivity. The status rule is the same as above. The BurstKin axis is built from its exact30 weighted graph; the external axis sources use each method’s own saved neighbour graph (30-NN, native weighted connectivities where available) with the same QC root cell and the same per-cell-type tercile rule; velocyto uses the common exact30 graph as a duplicate-graph control.

The root analysis uses one seed (0) and no bootstrap confidence intervals. The DPT axis is expression-derived, not an independent time course. The primary axis is the BurstKin result; the scVelo, UniTVelo, TopicVelo and cell2fate axes are fairness checks, not independent biological validations. The cell2fate axis is too weak to interpret. The QC arrows are scored on the per-cell scale and have label, source and field permutation controls (Supplementary Table 7); the MEM controls are in Supplementary Fig. S4 and the same table.

#### S8. CellRank downstream analysis

CellRank 2.0.7 was run in an isolated environment. The kernel was `VelocityKernel(xkey="Ms", vkey="velocity", conn_key="connectivities", backward=False)` with `model="deterministic"`, `similarity="correlation"` and `softmax_scale=None`. BurstKin and the six external graph-based methods were run on the common exact-30 graph; the six external methods were also run on their native graphs where available, and TopicVelo was run from its precomputed transition matrix (native arm only) because it does not define a cell–cell graph. We did not run terminal-state or fate-probability analysis. The counts are re-scored against the independent 29-edge truth; the comparison with the direct BurstKin orientation is retained as a separate consistency check. The input audit and direct reproduction checks are in Supplementary Table 9.

On the 29-edge truth, the common-graph BurstKin kernel retains 21/29 correct calls (21/3/5; precision 0.875; paired AUC 0.894); all six early-lineage directions and the Epiblast→Primitive Streak root are retained. scVelo deterministic on the common graph ties the correct count with higher precision (21/1/7; 0.955; AUC 0.951). Across the 1,036 gastrulation method–edge calls (14 kernels × 74 edges), no direct orientation is reversed; the dominant effect is softening. In the Arabidopsis root, the direct QC call (4/0/1) remains 4/0/1 (AUC 1.00), while the 18-edge MEM calls (17/0/1) become 12/1/5 on the common graph (MEM18 AUC 0.957; MEM15 AUC 0.987) and 15/0/3 on the native graph (AUC 1.00/1.00). One external method (scVelo stochastic) exceeds BurstKin by one MEM edge on the common graph; BurstKin remains highest on the native graph and on the 15-edge sensitivity subset. Reversals in the Arabidopsis analysis are rare (8 of 270 kernel–edge calls; 15 kernels × 18 edges; 3.0%). CellRank is a downstream consistency check, not an independent direction source.

##### S9. Controls, ablations and sensitivity

The gastrulation known-edge bootstrap uses 1,000 cell draws (seed 20261120). The candidate-edge bootstrap uses 1,000 draws; the cluster-label permutation uses 500 draws. The stage-decisive sensitivity uses the full-atlas stage composition; literature direction is retained when literature and stage conflict. The full 89,267-cell atlas is descriptive only (Supplementary Fig. S8).

The Arabidopsis 18-edge MEM controls are: real 17; label shuffling within groups 1.0; global label shuffling 2.1; random field 1.2; unspliced shuffling 1.0; velocity shuffling 4.5. These six are shown in Fig. 5f and in Supplementary Table 7. The QC controls are reported in Supplementary Methods S7 and Supplementary Table 7.

Benchmark uncertainty is reported in Supplementary Table 11: pooled AUC is 0.865 (95% interval 0.737–0.973) and pooled CBDir is 0.291 (0.178–0.393), with paired differences to the closest competitors including zero. The current text does not claim universal superiority.

##### S10. Software, reproducibility and random seeds

BurstKin 0.2.0 was used for all reported analyses, including the full-atlas sensitivity run (3,669-gene field). The Python environment is Python 3.11 with PyTorch 2.13, scanpy 1.11.5 (Wolf et al., 2018) and anndata 0.12.18; CellRank 2.0.7 used an isolated environment. The GPU is an RTX 4090D; the reported runs use 16 threads unless stated otherwise.

Random seeds: representation training and velocity field seed 0; NASC graph seed 0; known-edge bootstrap seed 20261120; candidate bootstrap seed 20261120; cluster-label permutation seed 20261120; strict null seed 111; UMAP seed 42 for the method-specific Fig. 2b embeddings; QC controls seed 20261124; 4sU agreement bootstrap seed 20261117; benchmark bootstrap seed 20261124. Supplementary Table 16 records the environment versions, seeds, input objects, analysis entrypoints, SHA-256 hashes of the active display items and the commands that regenerate the package; the analysis README files give the full per-step commands.

The runtime and memory benchmark is summarised in Supplementary Fig. S7c,d and in the source tables under `analysis/figS8_identifiability/tables/`. Across the reported runs, the 600-step representation and downstream steps took about 8–21 min per object. The earlier full 89,267-cell runtime benchmark (BurstKin 0.1.0, 664-gene field) took 16.3 min and 34.3 GB peak RSS on one RTX 4090D with 192 prediction threads; the current 0.2.0 full run (3,669-gene field) took 35.3 min and 162.8 GB peak RSS with 64 prediction threads. The subsampled 35,605-cell run took 20.9 min with 16 threads. All reported fits used CUDA for training and CPU for prediction; the table records the device and thread count for each row. These timings show that atlas-scale use is practical, but they are descriptive and not a controlled CPU-versus-GPU scaling benchmark.

---

### Supplementary Figures

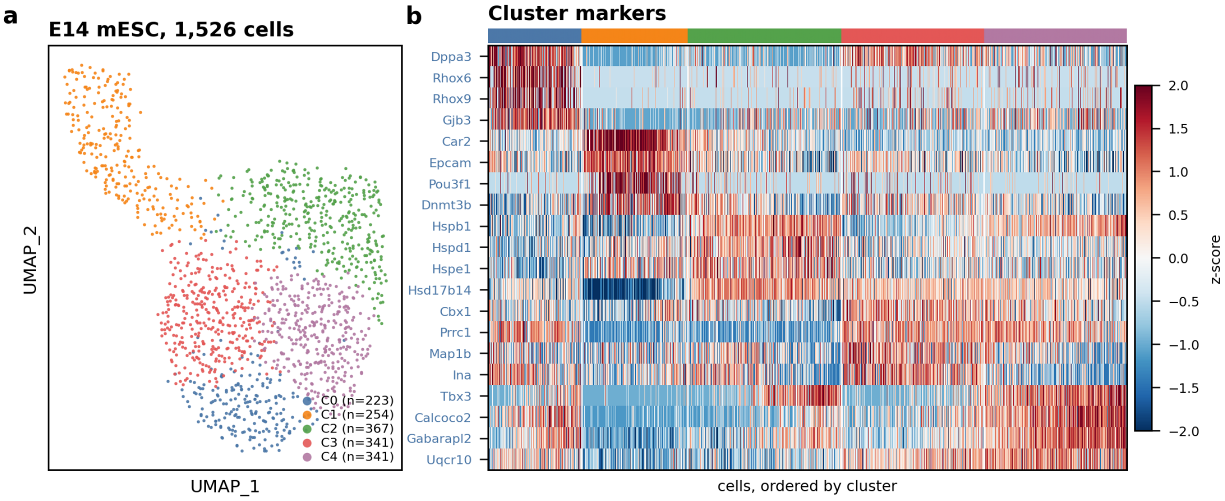


**Supplementary Figure S1 | E14 mESC is transcriptionally heterogeneous.** (**a**) UMAP of 1,526 E14 mESC cells coloured by five Leiden clusters (C0–C4; 223, 254, 367, 341 and 341 cells). (**b**) Marker-gene heatmap (per-cell z-score) for four representative genes per cluster: C0, *Dppa3*, *Rhox6*, *Rhox9* and *Gjb3*; C1, *Car2*, *Epcam*, *Pou3f1* and *Dnmt3b*; C2, *Hspb1*, *Hspd1*, *Hspe1* and *Hsd17b14*; C3, *Cbx1*, *Prrc1*, *Map1b* and *Ina*; C4, *Tbx3*, *Calcoco2*, *Gabarapl2* and *Uqcr10*. Clusters were obtained from the canonical 2,000-HVG exact-30 graph (Leiden resolution 1.0) and are display-only; they were not used in the NB2D fit. Source tables: `analysis/fig2/results/tables/fig2_e14_heterogeneity_umap.csv`, `fig2_e14_heterogeneity_heatmap.csv` and `fig2_e14_cluster_summary.csv`. File: `supplementary/figures/SuppFig_S1_e14_heterogeneity.png`.

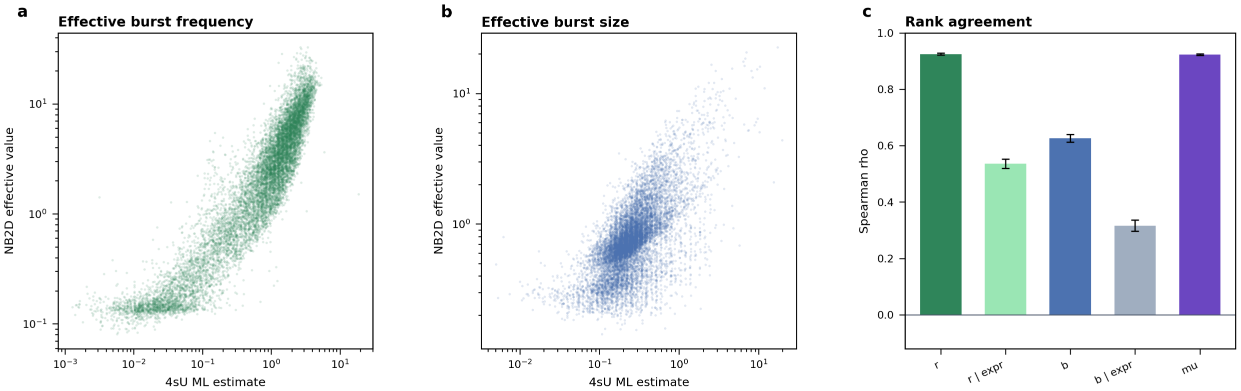


**Supplementary Figure S2 | NB2D effective parameters versus 4sU ML estimates.** (**a**) Effective burst frequency $r$ versus the NASC-seq2 authors’ pooled 4sU maximum-likelihood frequency, gene by gene. (**b**) Effective burst size $b$ versus the ML burst size. (**c**) Spearman rank agreement for $r$, $b$, the mean axis *mu*, and the corresponding partial correlations after controlling for mean expression. The frequency and mean axes are consistent; the size axis is weaker and attenuates after controlling for mean expression. The E14 intron-seqFISH sensitivity of Shah et al. (2018) is included in Supplementary Table 2. These are rank-level consistency checks, not molecular parameter validation. File: `supplementary/figures/SuppFig_S2_burst_agreement.png`.

---

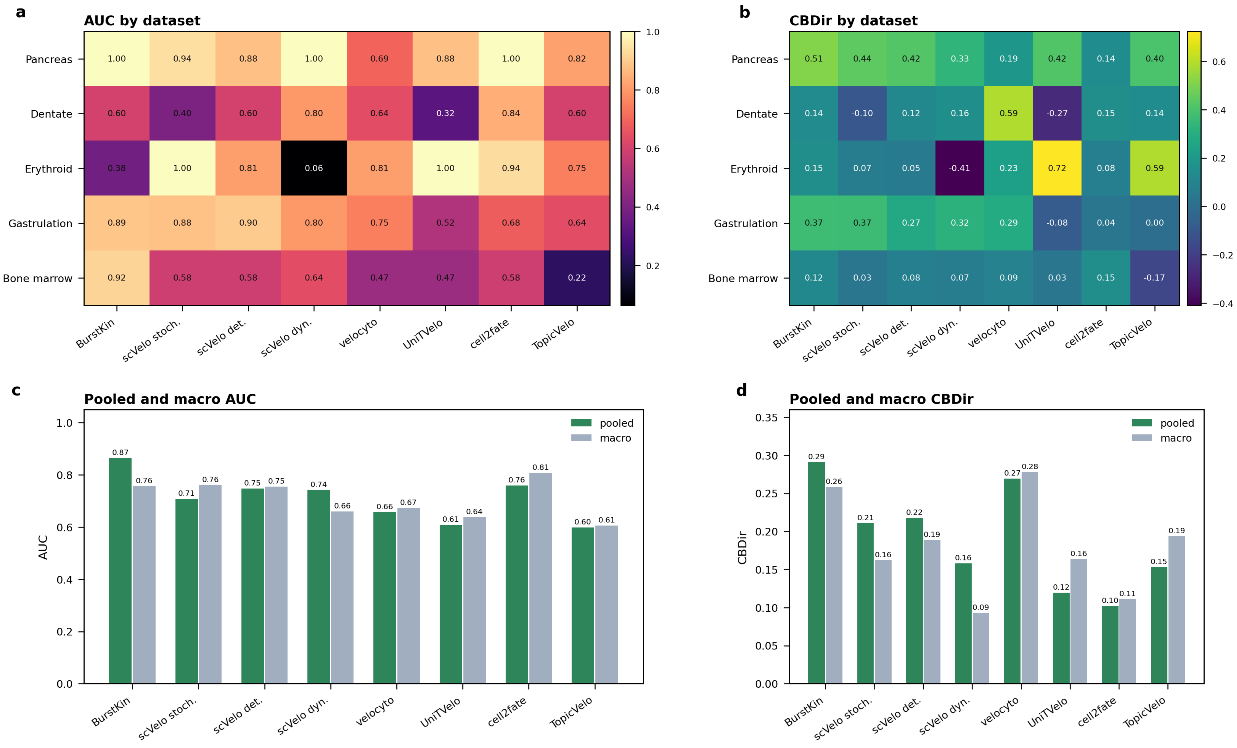


**Supplementary Figure S3 | Per-dataset and macro velocity benchmark metrics.** AUC and CBDir for the eight methods on the five benchmark datasets, with pooled and macro values. The figure makes the dataset dependence explicit: BurstKin is first on pooled AUC and pooled CBDir but not on every dataset, macro AUC favours cell2fate and macro CBDir favours velocyto. Source values are in Supplementary Table 12. File: `supplementary/figures/SuppFig_S3_benchmark_detail.png`.

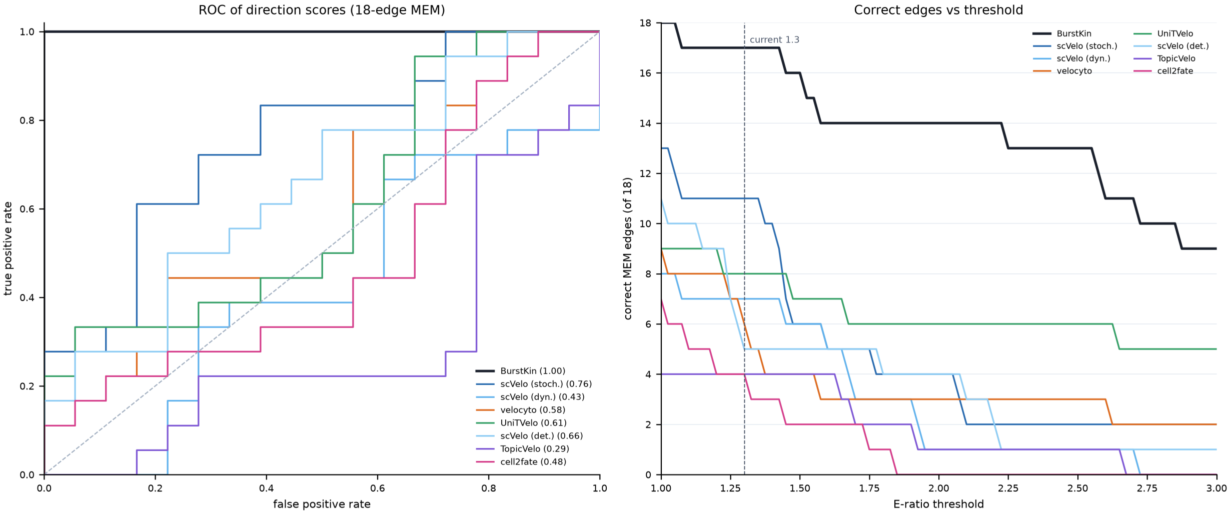


**Supplementary Figure S4 | Direction-score ROC and E-ratio threshold sensitivity in Arabidopsis root.** Positive = expected forward, negative = reversed; score = $\log2(E(a,b)/E(b,a))$. The threshold curve requires $|E(a,b) - E(b,a)| > 0.05$ and ratio ≥ threshold; the main figure uses 1.3. File: `supplementary/figures/SuppFig_S4_root_roc.png`.

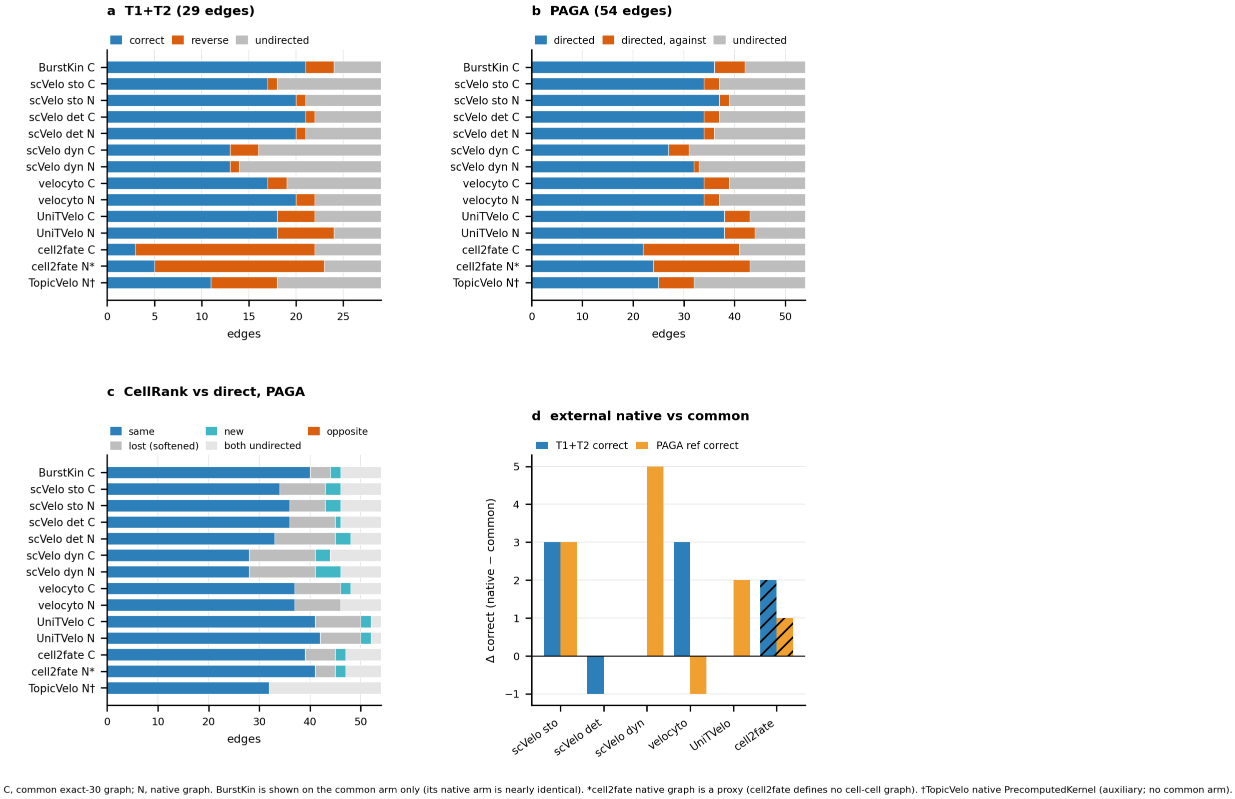


**Supplementary Figure S5 | CellRank downstream comparison on the gastrulation atlas.** Fourteen kernels (seven common, six external native and TopicVelo) across the 29-edge, early-six, root and 54-edge readouts; BurstKin is shown on the common arm only. CellRank preserves direct orientations and rarely reverses them; it is a downstream consistency check, not an independent truth. File: `supplementary/figures/SuppFig_S5_cellrank_gastrulation.png`.

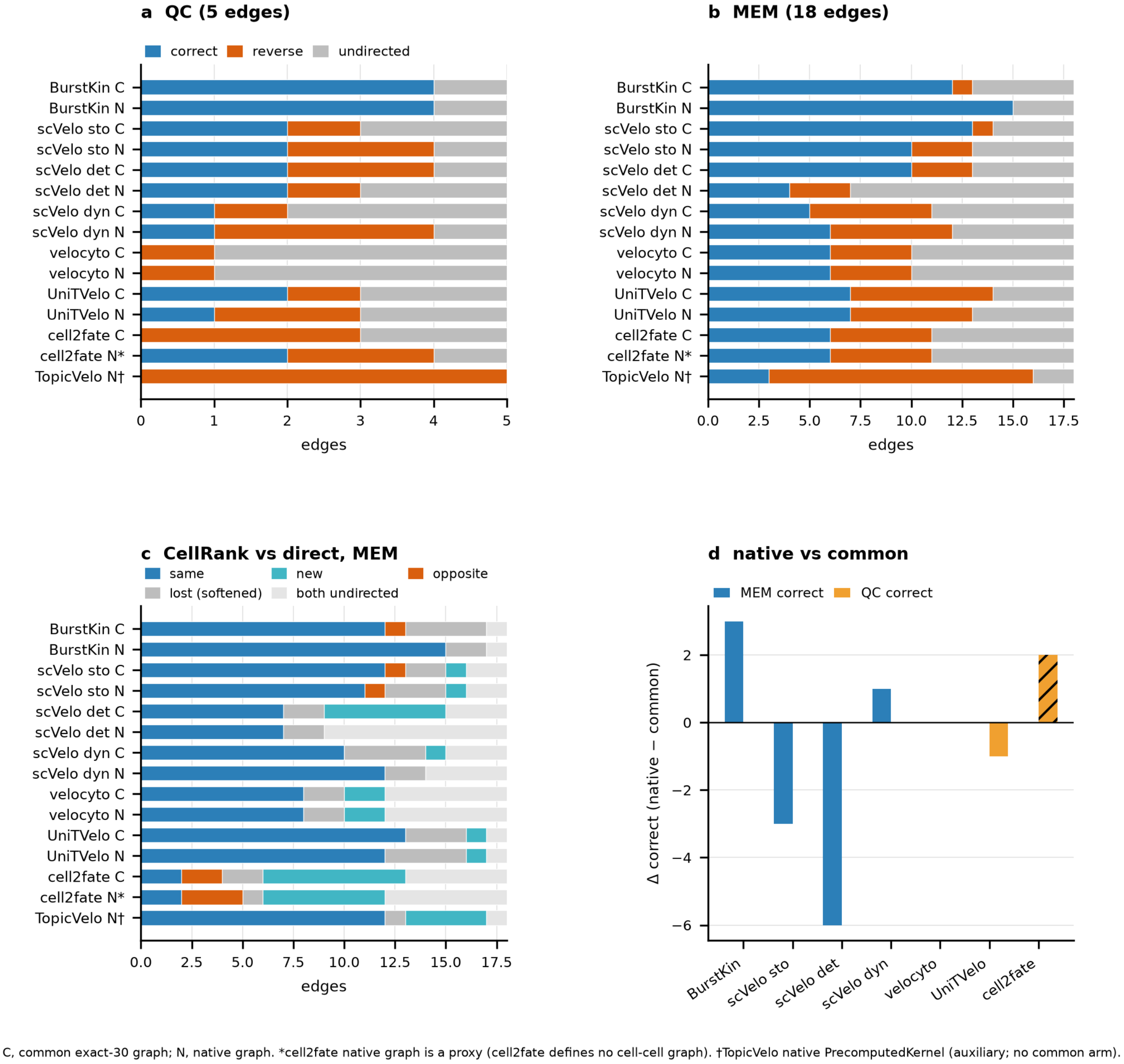


**Supplementary Figure S6 | CellRank downstream comparison on the Arabidopsis root.** QC and 18-edge MEM directions across the common and native graphs. The common-graph MEM result is softened (12/1/5) and one external method is one edge ahead; the native graph gives 15/0/3. File: `supplementary/figures/SuppFig_S6_cellrank_arabidopsis.png`.

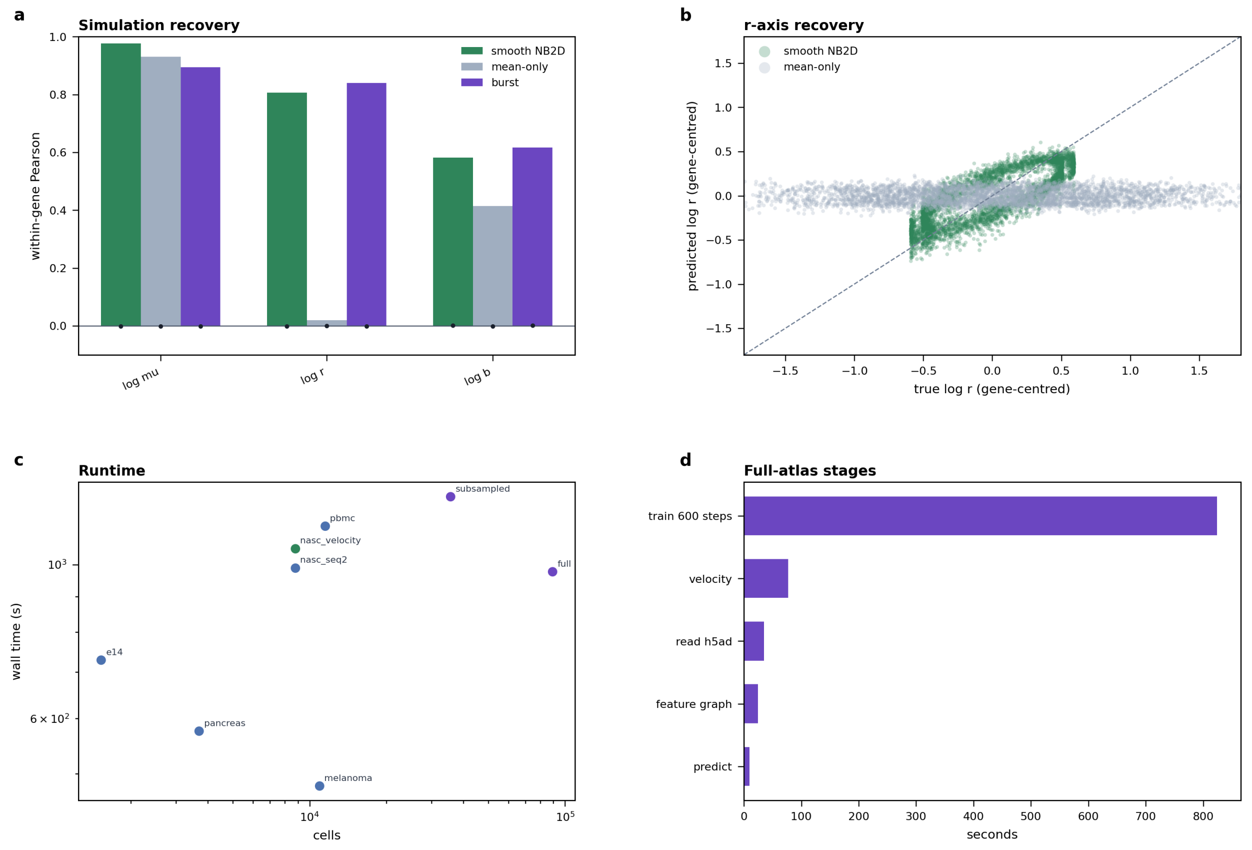


**Supplementary Figure S7 | NB2D simulation recovery and runtime.** (**a**) Within-gene Pearson recovery of `log mu`, `log r` and `log b` in three simulations: smooth NB2D (green), mean-only (grey) and Beta–Poisson burst (purple). For the Beta–Poisson simulation, $r$ and $b$ are the BP3 effective frequency and size. Black dots are the within-gene permutation null. (**b**) Gene-centred true versus predicted `log r`; the mean-only control is flat. (**c**) Wall time versus cell number for the runs in this study. (**d**) Stage timing for the full-atlas run. Simulations use 1,000 cells × 200 genes, an 80/20 train–held-out split, 600 training steps, seed 0 and 20 within-gene permutations. The readout is the effective NB2D representation, not molecular `kon`, `koff` or `ksyn`. Runtime rows use 16 threads except the earlier full-atlas prediction run (192 threads); that earlier run used a 664-gene field and reached 34.3 GB peak RSS. It is descriptive, not a current-pipeline benchmark; the current 0.2.0 full run is reported in the main text and S8. Source tables are in `analysis/figS8_identifiability/tables/`. File: `supplementary/figures/SuppFig_S7_identifiability.png`.

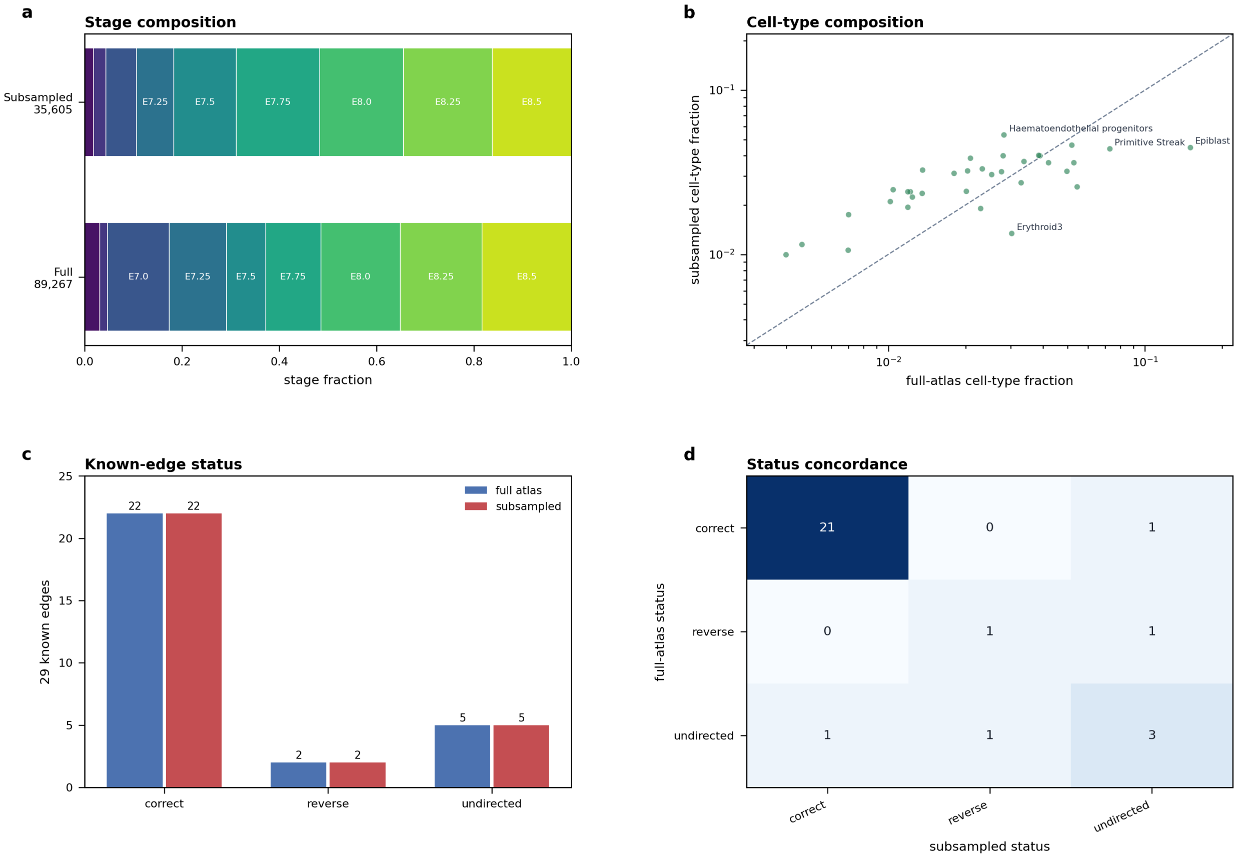



**Supplementary Figure S8 | Full-atlas stage composition and known-edge sensitivity.** (**a**) Stage composition of the full 89,267-cell atlas and the 35,605-cell subsampled atlas. (**b**) Cell-type fractions in the two objects; the 300-cell cap reduces Epiblast from 15.0% to 4.5% and enriches several rare types. (**c**) Status of the 29 putative known edges on the full atlas (22 correct, 2 reverse, 5 undirected) and on the current 2,935-gene subsampled field (22 correct, 2 reverse, 5 undirected). (**d**) Status concordance; 25 of 29 calls agree. The full-atlas field used the current BurstKin 0.2.0 protocol and 3,669 velocity genes; it is a descriptive sensitivity of atlas composition, with a root Epi→PS ratio of 2.251. The full atlas gave 45/54 directed PAGA edges, versus 42/54 in the current subsampled field. File: `supplementary/figures/SuppFig_S8_gastrulation_full.png`.

#### Supplementary Tables

**Supplementary Table 1 | Strict-null real-versus-background summary.** Per-dataset, per-method real median $|r|$, strict-null median $|r|$, gap and gene count. File: `supplementary/tables/SupplementaryTable1_specificity.csv`.

**Supplementary Table 2 | NB2D effective parameters versus 4sU ML and seqFISH.** Rank agreement for $r$, $b$, $mu$ and the listed sensitivities, including partial correlations that control for mean expression. The `section` column distinguishes the primary NASC-seq2 4sU analysis from the E14 intron-seqFISH orthogonal sensitivity of

Shah et al. (2018). $r$ and $b$ are the NB2D effective burst frequency and size; $mu = r \cdot b$. These are rank-level consistency checks, not molecular parameter validation. File: `supplementary/tables/SupplementaryTable2_burst_agreement.csv`.

**Supplementary Table 3 | 54-edge PAGA truth and provenance.** All 54 PAGA edges with `edge_id`, endpoints, role (`primary` or `excluded`), literature direction, stage AUC, stage-decisive flag, stage-against flag, citation and note. No velocity, transition matrix, CellRank output or method ranking is included. The 29 known edges are the `primary` rows; the 25 `excluded` rows are not scored. The full-atlas sensitivity of the same 29 edges is shown in Supplementary Fig. S8; it is descriptive and is not part of the truth table. File: `supplementary/tables/SupplementaryTable3_PAGA54_edges.csv`.

**Supplementary Table 4 | 29 known-edge evaluation and bootstrap intervals.** The 29 putative known edges with truth orientation, point E ratio, 95% cell-bootstrap interval, evaluation status and citation. The table supports Fig. 4d. File: `supplementary/tables/SupplementaryTable4_known29_edges.csv`.

**Supplementary Table 5 | Eight-method comparison on the 29 known edges.** Correct, reverse and undirected counts for BurstKin and the seven external methods, with precision among directed calls, paired AUC, and the same counts and AUC after excluding the two erythroid maturation edges. BurstKin and velocyto both recover 22/29; BurstKin has higher precision (0.917 versus 0.880) and fewer reverse calls (2 versus 3). On the full set, scVelo deterministic has the highest AUC (0.948 versus BurstKin 0.926); after removing the two erythroid edges, BurstKin reaches 22/0/5 with AUC 0.992, the highest among the eight methods on this boundary set (scVelo deterministic 0.984; velocyto 0.978). The full set is the primary result; the erythroid-excluded columns are a boundary analysis. File: `supplementary/tables/SupplementaryTable5_fig4_methods.csv`.

**Supplementary Table 6 | Arabidopsis root QC and 18-edge MEM calls.** Per-cell QC arrows (five edges) and the 18-edge MEM set for all methods, with E values, ratio, status and primary flag. File: `supplementary/tables/SupplementaryTable6_root_edges.csv`.

**Supplementary Table 7 | Arabidopsis root QC and MEM controls, and axis-source fairness.** Per-cell QC controls (label, source and field) and 18-edge MEM control summaries (real, label-within, label-global, random field, unspliced shuffle and velocity shuffle), plus the full axis-source fairness matrix. File: `supplementary/tables/SupplementaryTable7_root_controls.csv`.

**Supplementary Table 8 | Paired AUC for all cluster-level edge sets.** Threshold-free paired AUC for the Arabidopsis root QC, MEM18 and MEM15 sets (BurstKin axis and axis-source sensitivities), the gastrulation direct 29-edge set and its 41-edge stage-augmented sensitivity, the gastrulation CellRank kernels on the 29-edge set, and the Arabidopsis CellRank kernels on the QC, MEM18 and MEM15 sets. The score is the truth-oriented log E ratio; intervals are 1,000 edge-bootstrap draws (seed 20261120).

Correct, reverse and undirected counts are shown for context; the full edge set remains the primary result. File: `supplementary/tables/SupplementaryTable8_edge_auc.csv`.

**Supplementary Table 9 | CellRank downstream summary and combined-truth re-score.** Gastrulation and Arabidopsis summaries across the common and native graphs. The `known29_*` columns are the primary gastrulation score against the 29-edge truth; the direct-BurstKin columns are retained only as a consistency check. `known29_auc` is the paired AUC on the 29 gastrulation edges; `qc_auc`, `mem18_auc` and `mem15_auc` are the paired AUCs for the Arabidopsis edge sets. For gastrulation, BurstKin is reported on the common arm only; its native arm is nearly identical and is omitted. The Arabidopsis rows report the QC, 18-edge MEM and MEM15 counts. File: `supplementary/tables/SupplementaryTable9_cellrank.csv`.

**Supplementary Table 10 | Cross-scale primary-task ranks.** Per-task ranks (1 = best) among eight methods for the ten per-dataset benchmark comparisons (AUC and CBDir for each of five datasets; not pooled or macro) and the gastrulation 29-edge and Arabidopsis MEM18 AUC. Mean ranks are shown for 12 tasks and after excluding the two erythroid benchmark tasks (10 tasks). The MEM15 and QC AUCs are reported separately in Supplementary Table 8 and are not included in the mean. File: `supplementary/tables/SupplementaryTable10_cross_scale_ranks.csv`.

**Supplementary Table 11 | Benchmark uncertainty and aggregate-rank sensitivity.** Pooled AUC and CBDir with edge-bootstrap intervals, paired differences to the closest competitors, mean within-dataset ranks, top-3 counts, leave-one-dataset-out results, the common 31-edge sensitivity and the family-level sensitivity. File: `supplementary/tables/SupplementaryTable11_benchmark_uncertainty.csv`.

**Supplementary Table 12 | Per-dataset and pooled velocity benchmark metrics.** AUC and CBDir for eight methods on five datasets, plus pooled and macro rows. The table includes the macro values that are not shown in Fig. 3 (macro AUC: cell2fate 0.8082; macro CBDir: velocyto 0.2779). Rows with scope `pooled_no_erythroid` and `macro_no_erythroid` repeat the pooled and macro metrics after removing the erythroid dataset or the erythroid-lineage edges; on the edge-excluded set BurstKin has the highest pooled and macro AUC, while pooled and macro CBDir remain below velocyto. They are a boundary sensitivity, not a replacement for the full benchmark. File: `supplementary/tables/SupplementaryTable12_benchmark_metrics.csv`.

**Supplementary Table 13 | Dataset inventory.** Dataset, species, source, accession, cell and gene counts, and manuscript use. The readable summary is in Supplementary Methods S1. File: `supplementary/tables/SupplementaryTable13_datasets.csv`.

**Supplementary Table 14 | Arabidopsis root cluster-to-cell-type annotation.** Leiden cluster, cell count, the 16-class label, major type, median ERS score, ERS state and the merge/split note. The table documents how the 16 cell types used in Fig. 5 were derived. File: `supplementary/tables/SupplementaryTable14_annotation.csv`.

**Supplementary Table 15 | NASC two-way checkpoint consistency.** Velocity-side and expression-side checkpoint swaps on NASC-seq2, with the frozen values, deltas and the C0→C1 directed-flag change. The analysis is a consistency check, not a claim of a globally optimal checkpoint. File: `supplementary/tables/SupplementaryTable15_checkpoint_consistency.csv`.

**Supplementary Table 16 | Reproducibility manifest.** Environment versions, random seeds, input object paths, analysis entrypoints, SHA-256 hashes of the active display items and the commands that regenerate the SI tables, SI figures, PDFs and submission package. The runtime measurements are in Supplementary Fig. S7 and its source tables. File: `supplementary/tables/SupplementaryTable16_manifest.csv`.

**Supplementary Table 17 | Full-atlas pure-native external method benchmark.** Current BurstKin 0.2.0 and seven external methods on the complete 89,267-cell atlas, each using its own official/native preprocessing and gene selection; no BurstKin mask is applied. Columns report native gene counts, 29-edge correct/reverse/undirected calls, root status and E ratio, PAGA-54 directed edges, coherence where defined and runtime. scVelo deterministic is the strongest external method on 29 edges (20/4/5); UniTVelo is 18/7/4; velocyto is 7/6/7; cell2fate is globally reversed (2/11/7); TopicVelo is an auxiliary native transition-matrix row. BurstKin full is 22/2/5. File: `supplementary/tables/SupplementaryTable17_full_native_methods.csv`.

#### Supplementary Notes

##### Supplementary Note 1 | Why the parameters are effective

A single cell–gene count is one draw from a distribution. Even if the count were generated by a three-rate burst process, the three rates are not separately identifiable from that draw without additional structure. NB2D therefore estimates a two-parameter local description ($r$, $b$) with effective burst-frequency and burst-size interpretations. These effective values are useful because they define the model mean and variance used by the residual velocity. They are not molecular rate estimates. This boundary is a feature of the design, not a limitation to be argued away. The synthetic check in Supplementary Fig. S7 makes the boundary concrete: a smooth NB2D manifold recovers the mean and the $r$ axis, whereas a mean-only control recovers the mean but not $r$; a Beta–Poisson burst simulation recovers the mean, $r$ and $b$ at rank level. These are representation checks, not molecular rate recovery.

##### Supplementary Note 2 | What the strict null does and does not show

The strict null simulates independent genes with the fitted marginal parameters and the real library sizes, retrains the same model, and asks whether the method creates correlation between genes that are independent by construction. A positive real-minus-null gap means the method recovers real structure without manufacturing null structure. It does not mean that every real correlation is biological, and it does not replace a biological negative control. The representative null pair (*Rer1–Trappc4*) makes the failure mode of over-smoothing visible: MAGIC and SAVER inflate it, whereas BurstKin leaves it near zero. The test is deliberately conservative for methods that shrink correlations toward zero; the claim is about not manufacturing structure, not about maximizing every correlation.

##### Supplementary Note 3 | Velocity flow is not clonal ancestry

The visceral endoderm→gut edge is a useful boundary case. Five of eight velocity methods call it directed, and the local field is consistent across methods; the CRISPR recorder nevertheless shows clonal depletion between the two populations ($O/E = 0.513$, $z = -5.86$). The recorder tests shared ancestry, not direction, so the two observations are not in direct contradiction. They describe different objects: a local transcriptional flow and a bulk clonal transition. The correct use of a velocity edge is as a statement about local expression dynamics, not as a lineage map. The same caution applies to the exploratory candidates in Fig. 4f: they are graph calls with partial literature support, not new lineages.

---

#### References

The reference list is shared with the main manuscript.

---

#### Supplementary figure and table files

Main figures and supplementary display items are provided as separate PDF/CSV files. The source analysis table for each supplementary table is described in the corresponding table legend. All supplementary tables are also provided as a single Excel workbook: `supplementary/Supplementary_Tables.xlsx`.
